# Growth-Dependent Chromosome Remodeling Preferentially Positions Ribosomal RNA Promoters in RNAP-Accessible Regions in *Escherichia coli*

**DOI:** 10.64898/2026.12.28.777113

**Authors:** Vishal S. Sivasankar, Gesse Roure, Roseanna N. Zia

## Abstract

Rapidly growing bacteria dramatically increase ribosome production, requiring a disproportionate reallocation of cellular transcriptional capacity toward the ribosomal RNA (*rrn*) operons. Although decades of biochemical and systems-level studies have established the regulatory mechanisms and magnitude of this reallocation, how RNA polymerase (RNAP) becomes preferentially available to rrn operons, which occupy less than 1% of the *Escherichia coli* chromosome, remains poorly understood. Resolving this question requires a physical description of the cell that captures molecular interactions and spatial organization simultaneously, from individual biomolecules to the entire chromosome. Here, we develop an experimentally grounded, physics-based whole-cell model of *E. coli* at three growth rates, explicitly representing its sequence-accurate chromosome, RNAP, ribosomes, and more than 2,300 protein species as interacting physical objects. The model resolves how molecular interactions, diffusion, crowding, and chromosome mechanics collectively give rise to intracellular organization, allowing us to investigate the physical origins of RNAP allocation. Our simulations reveal a physical mechanism for the preferential allocation of RNAP to rrn operons during faster growth. Growth-dependent nucleoid remodeling enlarges pores near the nucleoid periphery, increasing their accessibility to RNAP, which preferentially localizes to these regions through size-dependent physical interactions rather than promoter-specific chemical recognition. Remarkably, this remodeling also preferentially positions the promoter sites of rrn operons within these RNAP-rich regions. Thus, rather than requiring RNAP to be specifically recruited to *rrn* loci, chromosome remodeling brings *rrn* promoters into regions where RNAP naturally accumulates, providing a physical explanation for their disproportionate access to transcriptional machinery during rapid growth.

**Significance:** Rapid bacterial growth requires more ribosomes, which are the molecular machines that synthesize proteins. To meet this demand, up to 60% of transcribing RNA polymerase is allocated to ribosomal RNA genes occupying less than 1% of the *Escherichia coli* chromosome. Our whole-cell simulations reveal an unexpected mechanism reversing the conventional picture of recruitment: chromosome remodeling preferentially brings ribosomal RNA promoters to where RNA polymerase naturally accumulates, rather than the reverse. Increasing ribosome abundance contributes to this remodeling, raising the possibility that ribosomes participate in regulating their own production through their physical presence in the cell. This discovery reveals how nonspecific physical interactions generate selective access to transcriptional machinery, opening new avenues for engineering gene expression through chromosome organization.

## Introduction

One of the fundamental requirements for rapid bacterial growth is the acceleration of ribosome biogenesis. Protein production consumes up to two-thirds of the cellular energy budget in *Escherichia coli* ^[1,2]^, and the demand for protein synthesis increases sharply during faster growth^[3–6]^, requiring up to a 10-fold increase in ribosome abundance—to as many as 70,000 translating ribosomes—to sustain the increased rate of protein synthesis^[7]^. Each *E. coli* ribosome comprises 53 ribosomal proteins and three ribosomal RNAs (rRNAs)^[8,9]^. Accordingly, faster growth requires substantial increases in transcription of both ribosomal-protein-encoding mRNAs and rRNA^[7,10,11]^. Because rRNA availability is rate-limiting for ribosome biogenesis, the ability of bacteria to upregulate rRNA transcription is central to their capacity for rapid growth^[12,13]^.

Decades of biochemical investigation sought to explain how bacteria achieve the transcriptional upregulation required for accelerated ribosome biogenesis. Discovery of the stringent response identified key regulatory molecules, including the alarmone ppGpp and RNA polymerase (RNAP), and established the central role of rRNA synthesis in regulating ribosome biogenesis^[14–23]^. Advances in genome mapping and sequencing identified the chromosomal locations of the seven *rrn* operons encoding rRNA^[24–26]^, while subsequent studies established promoter activity as a principal determinant of *rrn* transcription ^[27–30]^. In particular, ppGpp and DksA were identified as key regulators of *rrn* promoter activity^[31–33]^. These discoveries established several of the biochemical mechanisms through which bacteria regulate the production of rRNA and, consequently, ribosomes.

Accelerating ribosome biogenesis, however, requires not only upregulating individual *rrn* promoters but also preferentially allocating the cell’s transcriptional machinery to these few genomic loci. This recognition broadened the biochemical picture of *rrn* regulation into a systems-level resource-allocation problem ^[29,34,35]^: how is the finite cellular pool of RNAP distributed among competing transcriptional demands as growth rate increases? Although direct imaging of RNAP spatial distributions was not yet possible, quantitative measurements of transcriptional output revealed a striking shift toward ribosome production. During slow growth, approximately 31% of *E. coli* ’s transcriptome is devoted to ribosome-related RNA species, increasing to more than 70% during faster growth **[Fig. 1A,B]** ^[36–38]^. Thus, a remarkably small fraction of the genome accounts for more than two-thirds of cellular transcriptional output. Subsequent proteomic measurements quantified growth-dependent changes in the abundance of RNAP and other components of the transcriptional machinery **[Fig. 1C]** ^[7,34,37,39]^. Building on these measurements, Klumpp, Hwa, and co-workers developed quantitative models of RNAP allocation that revealed the extraordinary extent to which RNAP is preferentially reallocated toward rRNA synthesis to support accelerated ribosome biogenesis^[35]^.

**Figure 1:**
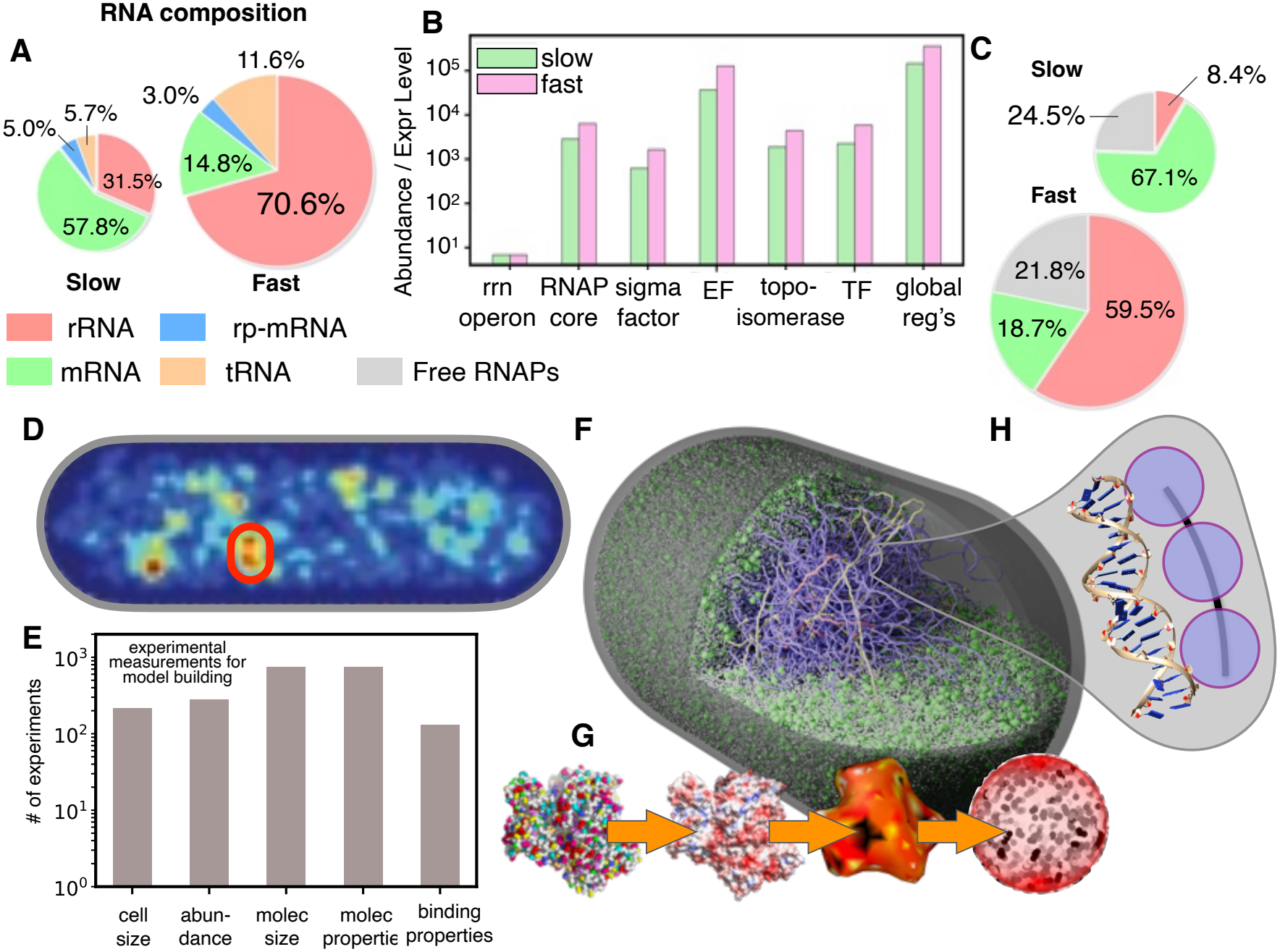
Growth-dependent reallocation of transcriptional resources toward ribosome biogenesis and the physiological construction of a whole-cell model to investigate its physical origins. (A) RNA composition during slow and fast growth (0.46 and 2.3 doublings/hr), comprising ribosomal RNA (rRNA), messenger RNA (mRNA), ribosomal-protein-coding mRNA (rp-mRNA), and transfer RNA (tRNA). (B) Growth-dependent abundances of biomolecules involved in *rrn* transcription. EF: Elongation factor, TF: Transcription factors. (C) Growth-dependent redistribution of the total RNAP pool among rRNA transcription, mRNA transcription, and free RNAP, based on estimates from Klumpp and Hwa^[35]^. (D) Fluorescence microscopy image showing spatial heterogeneity and clustering of RNA polymerase (RNAP) during fast growth. Adapted with permission from Weng et al. ^[41]^. (E) Over 2,100 experimental measurements of *E. coli* physiology and molecular properties underpin model construction. (F) Simulation snapshot of the physically resolved whole-cell model. (G) Atomistic-to-colloidal mapping of protein size and electrostatic properties, illustrated using pyruvate dehydrogenase (PDB: 1L8A^[42]^). (H) Chromosome representation preserving genomic sequence order at 10 base pairs per bead. Ribosomes are represented as spherical colloids with a radius of 13.5 nm. Charges for DNA beads, RNAP and ribosomes are derived from experimentally reported physiological values^[43,44]^. Details of parameter sources are provided in SI Appendix, Table S1.

These advances established both the biochemical regulation of *rrn* transcription and the extraordinary redistribution of cellular transcriptional capacity required to accelerate ribosome biogenesis. Yet they left an important physical question unresolved: how does RNAP become preferentially available to the seven non-contiguous *rrn* operons, which together occupy less than 1% of the chromosome^[26,37,40]^? The increase cannot be accounted for simply by recruitment from the freely diffusing RNAP pool; rather, RNAP previously engaged in transcription elsewhere in the genome must be reallocated toward *rrn* transcription **[Fig. 1D,E]**. While promoter-level regulation governs transcriptional activity, it does not by itself explain how bacteria physically achieve this preferential redistribution of transcriptional machinery toward rRNA synthesis.

Advances in fluorescence and single-molecule imaging added a spatial dimension to the RNAP-allocation problem, revealing pronounced growth-dependent changes in the organization of RNAP and the chromosome and motivating new hypotheses for their underlying physical mechanisms (**Fig. 1D**, from Weng et al.^[41]^). In a series of influential studies, Jin, Cabrera, and co-workers connected RNAP clustering to active rrn transcription and nucleoid organization. Cabrera and Jin first showed that RNAP, distributed relatively homogeneously throughout the nucleoid during slow growth, reorganizes into distinct clusters during faster growth. When transcription was globally inhibited using rifampicin, these clusters dispersed and the nucleoid expanded, suggesting that RNAP clustering and chromosome compaction were associated with active transcription^[40]^. To test the connection more directly, they introduced an extrachromosomal plasmid carrying an rrn operon and observed the appearance of an additional RNAP cluster associated with the plasmid, strengthening the proposed link between active rrn transcription and localized RNAP accumulation^[45]^. Subsequent experiments further examined the coupling between transcription and chromosome organization, showing that global transcription inhibition simultaneously dispersed RNAP foci and expanded the nucleoid^[46]^. Together, these observations supported a picture in which intense rrn transcription drives RNAP clustering and contributes to the associated nucleoid organization.

Gaal et al. subsequently offered a different interpretation of this coupling, focusing on chromosome organization itself accompanying RNAP localization^[47]^. They showed that *rrn* operons widely separated along the chromosome become spatially colocalized during faster growth, suggesting that growth-dependent nucleoid reorganization could bring these loci together and thereby facilitate their transcription. Importantly, this colocalization persisted even when *rrn* transcription was disrupted through defective promoters. Thus, the spatial association of *rrn* loci did not require their active transcription, challenging the interpretation that chromosome reorganization arises principally from high RNAP occupancy and intense *rrn* transcription. These findings raised the possibility of a different causal sequence: chromosome reorganization accompanying faster growth may itself facilitate the upregulation of rRNA transcription needed for accelerated ribosome biogenesis, rather than arising solely as a consequence of that transcription.

Jin and co-workers subsequently incorporated the spatial association of multiple *rrn* operons into their interpretation, while maintaining that active rRNA synthesis drives the formation and compartmentalization of RNAP foci. They proposed that transcription-induced DNA supercoiling and other macromolecular interactions could contribute to this organization ^[48]^. Further evidence of the coupling between chromosome structure and RNAP localization came from Weng et al., who inhibited DNA gyrase in fast-growing cells exhibiting compact nucleoids and prominent RNAP foci. The resulting dispersal of RNAP clusters demonstrated that perturbations to chromosome topology can disrupt their spatial organization ^[41]^.

Collectively, these experiments established that RNAP localization, *rrn* operon organization, and nucleoid structure are strongly coupled during bacterial growth. Yet the physical mechanisms underlying this coupling remain unresolved. In particular, while active transcription can contribute to RNAP clustering and chromosome organization, the persistence of *rrn* colocalization when transcription is disrupted suggests that chromosome reorganization is not simply a consequence of transcriptional activity. The experiments therefore raise a question with important implications for the upregulation of rRNA transcription: Can growth-dependent chromosome reorganization itself contribute to the preferential availability of RNAP to *rrn* operons? Understanding this coupling requires moving beyond observations of RNAP foci and nucleoid morphology to resolve the physical interactions governing their organization.

Understanding how chromosome organization influences RNAP localization and its accessibility to *rrn* promoters requires resolving molecular interactions and spatial organization simultaneously, from the scale of individual biomolecules to the entire cell. Detailed experimental interrogation of nucleoid structure and the dynamic locations of intracellular biomolecules remains challenging, making computational modeling a powerful complement to experiments, particularly when grounded in proteomic, genomic, and other physiological measurements. Dynamic simulations provide access to molecular interactions, diffusion, and spatial organization over time, but necessarily involve tradeoffs between physical resolution, biochemical detail, and accessible timescales ^[49]^. All-atom models resolve molecular interactions at atomic resolution but are generally limited to relatively short timescales; in contrast, systems biology models integrate extensive metabolic and gene-regulatory processes over cellular timescales by sacrificing explicit physical resolution^[50–54]^. These complementary approaches have been reviewed extensively^[49,55–58]^.

Between these limits, mesoscale, physically resolved whole-cell modeling provides simultaneous access to molecular interactions, diffusion, crowding, confinement, chromosome morphology, and cell-wide spatial organization, albeit with reduced biochemical detail. Recent studies of protein synthesis rates and nucleoid organization in bacteria have demonstrated the ability of such models to uncover biological mechanisms arising from molecular diffusion, physicochemical interactions, and cytoplasmic organization. This approach is distinct from kinetics-based whole-cell models developed by the Covert and Luthey-Schulten groups, which capture highly coupled metabolic and gene-regulatory processes while largely abstracting away the physical representation of intracellular components^[50–54,59]^. Rather than replacing these approaches, physically resolved models complement them by revealing how molecular-scale interactions and cellular organization can influence biological function.

We previously used mesoscale, physically resolved simulations to uncover a mechanism by which bacteria accelerate protein synthesis during faster growth^[60,61]^. We constructed a physiologically accurate, crowded cytoplasm in which individual ribosomes, native proteins, and ternary complexes were represented as diffusing and interacting physical objects. The model is grounded in more than 2,100 measurements from published experimental studies, spanning cell mass, cell volume, protein abundances, molecular size distributions, and in vitro translation kinetics (**Fig. 1E**). These measurements allowed intracellular crowding, molecular stoichiometry, and cellular composition to vary quantitatively with growth rate, reproducing experimentally reported physiological states (Fig. 1D in Ref.^[61]^). Remarkably, the model predicted the absolute rate of mRNA translation elongation and its acceleration during faster growth, revealing how changes in molecular stoichiometry and crowding reduce the waiting time for codon-recognition testing at the ribosomal A-site. In particular, this mechanism explained how a 15-fold increase in protein synthesis rate accompanies only a 9-fold increase in ribosome abundance during faster growth. Thus, growth-dependent changes in molecular composition and crowding were shown to contribute directly to the increased productivity of individual ribosomes.

To investigate the biological consequences of chromosome organization, we also developed a framework for constructing a sequence-accurate chromosome at 10-base-pair resolution within a physically resolved whole-cell model. Our first demonstration was in the minimal bacterium JCVI-Syn3A, for which we constructed an experimentally grounded representation of its genome, proteome, and ribosomes, including residue-level characterization of protein charge and size distributions. The cytoplasm and nucleoid were constructed directly from experimental measurements^[62–64]^ and enclosed within a spherical membrane at the physiological size and geometry of JCVI-Syn3A^[49]^. Individual DNA segments and cytoplasmic biomolecules interact as physical objects, allowing crowded diffusion and molecular binding interactions to emerge from their underlying physical properties. To achieve this resolution, we refined our chromosome representation from 100 to 10 base pairs per simulation bead using sequence information from Breuer et al.^[62]^. Chromosomal DNA was modeled as a bead–spring polymer, with stretching and bending stiffness informed by established theoretical and experimental estimates^[65]^ and previous coarse-grained DNA models ^[66–68]^. The cell was populated with experimentally reported abundances of ribosomes and cytoplasmic proteins^[62]^, whose molecular sizes and surface charges were determined from experimentally resolved structures ^[69]^ and AlphaFold predictions^[70]^. We further developed a pipeline to extract residue-level electrostatic, hydrophobic, and size information from structures available through the Protein Data Bank^[69]^, AlphaFold^[70]^, and homology-based methods. Full methodological details are provided in^[49]^.

Using this framework, we explained why JCVI-Syn3A, like many other Mycoplasma, exhibits an expanded, cell-spanning nucleoid, in contrast to the compact nucleoid surrounded by ribosome-rich cytoplasm characteristic of bacteria such as *E. coli*. This striking difference in chromosome organization has been associated with distinct strategies for spatially separating transcription and translation^[58,71,72]^. Our simulations revealed that Syn3A’s unusually high abundance of positively charged proteins drives its expanded nucleoid organization. Thus, differences in the physicochemical properties of cellular constituents can give rise to fundamentally different spatial organizations of the chromosome and the protein synthesis machinery.

Having previously uncovered a physical mechanism by which bacteria increase the productivity of individual ribosomes during faster growth, we now investigate a complementary aspect of bacterial growth physiology: how the physical organization of the cell may facilitate the production of more ribosomes by favoring RNAP access to rRNA genes. In the present work, we integrate and extend these previously validated cytoplasmic and chromosome-resolved modeling capabilities to construct a physically resolved whole-cell model of *E. coli* across three growth rates. Building on our earlier whole-cell framework for the minimal bacterium JCVI-Syn3A^[49,62,73,74]^, we expand our *E. coli* physiological database, proteomics pipeline, swelling Monte Carlo method for chromosome construction, and cell-enclosure algorithms to instantiate its sequence-accurate genome, RNAP, proteome, and ribosomes within a capsule-shaped cell. The resulting model explicitly represents more than 2,300 species of proteins in a physiologically accurate, growth-dependent cytoplasm, together with the chromosome and individual ribosomes and RNAP molecules. Constructed from thousands of published experimental measurements, the model reproduces the physiological changes in cellular composition, molecular abundances, and crowding across growth rates. By simultaneously resolving chromosome organization, intracellular crowding, and the motion of millions of interacting biomolecules throughout the cell, we can directly investigate how growth-dependent changes in cellular physiology reshape the spatial organization of RNAP and the accessibility of its genomic targets.

Our simulations reveal a previously unrecognized physical mechanism for the preferential spatial association of RNAP and *rrn* promoters during faster growth. Growth-dependent nucleoid remodeling enlarges pores near the nucleoid periphery, increasing their accessibility to RNAP, which preferentially localizes to these regions due to its molecular size rather than promoter-specific chemical recognition. Remarkably, this remodeling also preferentially positions the promoter sites of *rrn* operons within these RNAP-rich regions, as demonstrated by comparison with 100,000 randomly sampled sets of other operon promoters. Thus, rather than requiring RNAP to be specifically recruited to *rrn* loci, chromosome remodeling brings *rrn* promoters into regions where RNAP naturally accumulates, providing a physical explanation for their disproportionate access to transcriptional machinery during rapid growth. This mechanism may facilitate the increased rRNA transcription required for accelerated ribosome biogenesis and, more broadly, reveals how nonspecific physical interactions can contribute to gene regulation by selectively increasing the accessibility of particular genomic loci to transcriptional machinery.

## Results

### The spatial organization of the *E. coli*’s chromosome and gene expression machinery emerges from physicochemical interactions

To investigate the physical origins of preferential *rrn* promoter accessibility, we first established that our physically resolved whole-cell model, constructed from experimentally measured cellular composition and molecular properties, recovers the experimentally observed spatial organization of the chromosome, RNAP, and ribosomes in *Escherichia coli* during B-period growth without prescribing their spatial distributions. As described in the Introduction, our model explicitly represents chromosomal DNA, ribosomes, RNA polymerase (RNAP), and more than 2,300 species of proteins within a spherocylindrical cellular volume **(Fig. 1F)**, with an implicit cytosol. The model was constructed using extensive experimental data on E. coli cellular composition and molecular properties, including cell dimensions, molecular abundances, nucleoid-associated protein (NAP) composition, molecular sizes, electrostatic properties, and DNA–protein interactions **(Table S1)**[7,39,75,78–97]. These data were assembled from published experimental measurements and used to construct physiological models at three growth rates: 0.46, 0.76, and 1.27 doublings/hr **Table 1)**. Each growth condition is represented by its corresponding molecular abundances, cellular dimensions, NAP composition, protein charge distribution, and intracellular packing fraction, while temperature, pH, salt concentration, and genome copy number are held constant.

**Table 1.** Cellular composition, NAP abundance, and geometric parameters across three growth conditions. *^a^*Average abundance in B-period sub-population (zero-age cells) assumed to be 1*/*(2 *· ln*2) times population-average, following steady-state exponential growth framework^[7]^. *^b^* Cell volume at B-period assumed 1*/*(2*·ln*2) times population-average. Cell volumes reported as population averages^[75]^. Following Ref.^[39]^ we applied a 40% correction factor for original overestimates and accordingly assumed constant whole-cell aspect ratio (*L/W* ). *^c^*Total volume fraction, *ϕ_tot_*, accounts for variation in molecular size (see *Methods*).

|  |  | **Growth condition** |  |  |
| **Category** | **Quantity** | **0.46 dbl/h** | **0.76 dbl/h** | **1.27 dbl/h** |
|  |  | Glucosamine | Glucose | Glycerol |
|---|---|---|---|---|
| Biomolecular abundance<sup>a</sup>,<sup>b</sup> | Total proteins | 1,981,784 | 2,417,250 | 3,768,133 |
|  | Ribosomes | 3,607 | 5,686 | 14,558 |
|  | RNAPs | 2,885 | 2,855 | 3,750 |
| NAP abundance<sup>a</sup> | MatP | 22 | 38 | 18 |
|  | SlmA | 208 | 218 | 354 |
|  | SeqA | 1,582 | 1,958 | 2,460 |
|  | Fis | 1,242 | 2,541 | 4,014 |
|  | H-NS | 17,826 | 16,260 | 32,316 |
|  | HU | 78,565 | 95,890 | 132,407 |
| Cell property | Total cell volume (fL)<sup>b</sup> | 1.25 | 1.34 | 1.68 |
| Protein charge balance | Number of (+):(-) proteins | 1:6.9 | 1:3.3 | 1:8.9 |
| Crowding | Total volume fraction<sup>c</sup> | 0.19 | 0.21 | 0.27 |

The sequence-accurate chromosome is represented as a closed-loop bead–spring polymer at a resolution of 10 base pairs per bead, allowing its conformation and spatial organization to evolve dynamically through interactions with itself, surrounding biomolecules, and the enclosing cell membrane **(Fig. 1G)**.Ribosomes, RNAP, and cytoplasmic proteins are represented as individual molecular objects, with sizes and physicochemical properties derived from experimentally measured structures and molecular data **(Fig. 1H)**. All molecular constituents undergo Brownian motion governed by their bonded, electrostatic, and excluded-volume interactions. Details of the molecular coarse-graining, multiscale mapping, interaction potentials, and simulation methodology are provided in *Methods*.

Importantly, the intracellular spatial distributions of DNA, ribosomes, RNAP, and proteins are not prescribed. During model initialization, molecular constituents are distributed throughout the simulation cell, after which the chromosome dynamically self-organizes into a nucleoid while ribosomes, RNAP, and cytoplasmic proteins redistribute through Brownian motion and their physical interactions. The resulting spatial organization therefore emerges from the dynamics and physicochemical interactions of molecular constituents whose abundances and physical properties are drawn from experimental measurements. This approach extends our previous physically resolved modeling of cytoplasmic subvolumes, which successfully explained the acceleration of protein synthesis during faster growth[60,61], to the organization of biomolecules throughout an entire bacterial cell [49].

To determine whether the resulting intracellular organization is consistent with that observed in living cells, we compared the simulated spatial distributions of DNA, ribosomes, and RNAP with fluorescence microscopy measurements reported for *E. coli* during B-period growth at a comparable growth rate (0.79 doublings/hr)[76,77]. **Figure 2** compares the corresponding longitudinal spatial distribution profiles from simulations and experiments. The model reproduces the characteristic central enrichment of chromosomal DNA and formation of a compact nucleoid **(Figure 2A)**. Ribosomes exhibit the opposite distribution, becoming depleted from DNA-rich regions and enriched toward the cell poles, consistent with the experimentally observed spatial segregation of the transcriptional and translational machinery **(Figure 2B)**. RNAP exhibits a distinct, heterogeneous distribution, with enrichment near the nucleoid periphery, also consistent with experimental observations **(Figure 2C)**.

**Figure 2:**
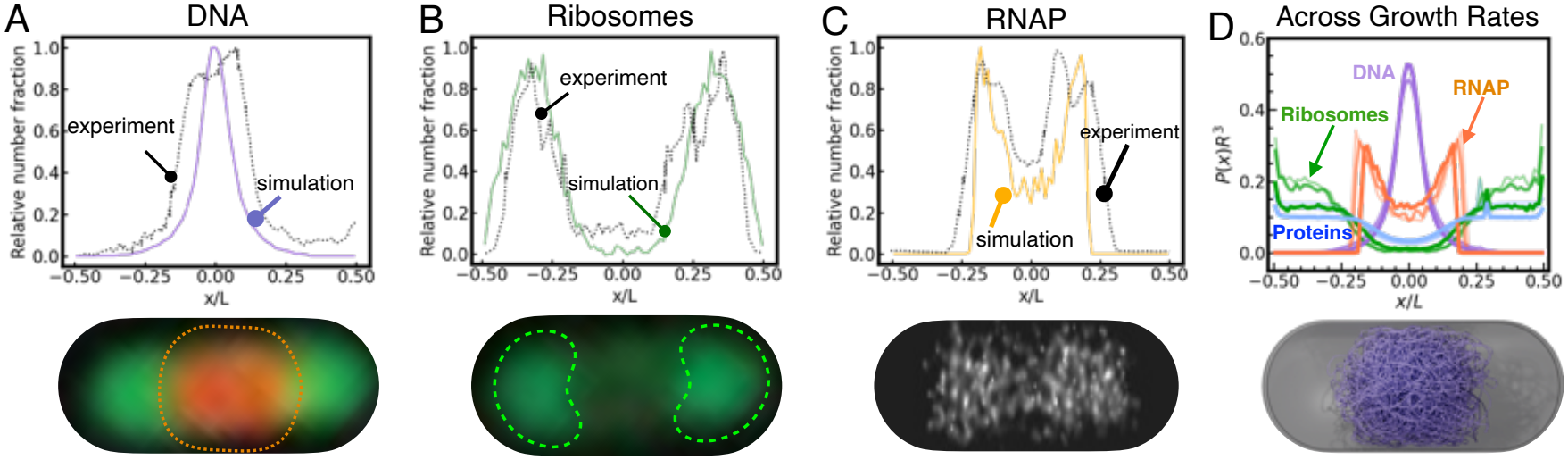
Experimentally observed intracellular organization emerges from molecular interactions and is remodeled during faster growth. Simulated longitudinal distributions of (A) DNA and (B) ribosomes at 0.76 doublings/hr, compared with experimental measurements in EZRDM medium^[76]^. (C) Corresponding comparison for RNA polymerase (RNAP) with experimental measurements in M9 medium^[77]^. The bottom panels in A–C display the corresponding fluorescence microscopy images. Adapted with permission from Refs.^[76,77]^. (D) Spatial probability distributions along the normalized cell long axis (*x/L*) for DNA, ribosomes, RNAP, and cytoplasmic proteins. Increasing line thickness and opacity indicate increasing growth rate, corresponding to 0.46, 0.76, and 1.27 doublings/hr. Despite increasing chromosome compaction and ribosome exclusion, RNAP penetrates further into the nucleoid during faster growth. A representative simulated chromosome conformation is shown below.

Together, these results demonstrate that the principal experimentally observed features of intracellular organization, including nucleoid formation, ribosome partitioning, and RNAP localization, can be recovered through the physicochemical interactions of the cell’s molecular constituents. Having established this agreement with experiment, we next investigated how growth-dependent changes in cellular composition and molecular crowding reshape these distributions, potentially altering the spatial accessibility of the chromosome to transcriptional machinery.

### Growth-dependent chromosome compaction differentially affects the spatial organization of transcriptional and translational machinery

Growth rate substantially alters the physiological composition of E. coli, including cell size, ribosome abundance, and intracellular molecular crowding[7,39,75,91]. These changes accompany a dramatic increase in ribosome production and the preferential allocation of RNAP to the seven rrn operons, whose transcriptional activity is central to the regulation of ribosome biogenesis[12,13]. Although growth-dependent changes in cellular composition are well documented, systematic measurements of intracellular spatial organization under matched growth conditions and cell-cycle stages remain limited. We therefore used our physically resolved whole-cell model to investigate how physiological changes accompanying faster growth reshape the spatial organization of DNA, ribosomes, and RNAP.

We performed simulations at three growth rates, 0.46, 0.76, and 1.27 doublings/hr, using the experimentally informed physiological composition corresponding to each condition **(SI Appendix, Table 1)**. These conditions account for growth-dependent changes in cell volume, the abundances of ribosomes, RNAP, and more than 2,300 species of proteins, the composition of six types of nucleoid-associated proteins (NAPs), the relative abundances of positively and negatively charged proteins, and the total intracellular packing fraction. Additional genomic, proteomic, molecular charge, and size information is available in the GitHub repository. We tracked the positions and motions of DNA, ribosomes, RNAP, and cytoplasmic proteins over simulation times of *O*(10) milliseconds, sampling their spatial distributions at multiple time points. As established in the previous section, the resulting distributions emerge dynamically from molecular interactions rather than prescribed spatial organization.

**Figure 2D** reveals pronounced changes in intracellular organization across the three growth conditions. As growth rate increases, the chromosome becomes progressively more compact, with DNA increasingly concentrated near the cell center. Concurrently, ribosomes become more strongly excluded from the DNA-rich nucleoid and increasingly concentrated in the cytoplasmic regions near the cell poles. This growth-dependent segregation is consistent with the spatial separation of transcriptional and translational machinery observed experimentally[76,77]. Surprisingly, RNAP exhibits the opposite trend: despite increasing chromosome compaction, RNAP penetrates further into the nucleoid while retaining its characteristic enrichment near the nucleoid periphery. Thus, the increasingly compact nucleoid becomes less accessible to ribosomes but more accessible to RNAP.

This increased accessibility of the chromosome to RNAP is particularly intriguing given the increased demand for rRNA transcription during faster growth. These contrasting distributions suggest that nucleoid compaction does not uniformly restrict macromolecular penetration. Instead, molecular size and the local physical environment appear to govern how different macromolecules partition between the nucleoid and surrounding cytoplasm. To investigate the physical basis of this behavior, we next examined how growth-dependent changes in molecular crowding and osmotic pressure accompany chromosome compaction and intracellular molecular partitioning.

### Growth-dependent molecular partitioning creates distinct intracellular crowding environments

The contrasting growth-dependent distributions of ribosomes and RNAP suggest that molecular size and intracellular crowding play important roles in nucleoid compaction and macromolecular partitioning. Conversely, the spatial redistribution of these macromolecules may itself alter the physical environment of the chromosome. To investigate these physical contributions, we characterized spatial variations in molecular packing and osmotic pressure across the three growth conditions. Increasing molecular packing generally increases osmotic pressure, and elevated cytoplasmic osmotic pressure is known to promote nucleoid compaction [49,98–107]. Moreover, differences in molecular size and diffusivity influence the contributions of individual species to intracellular osmotic pressure. We therefore examined how the spatial partitioning of different macromolecules accompanies changes in crowding and nucleoid organization.

We mapped molecular crowding throughout the cell by calculating the local volumetric packing fraction (*ϕ*), defined as the fraction of a given volume occupied by biomolecules:

[math1]

where *V*_molecules_ is the total volume occupied by biomolecules within a local sampling volume *V***_x_**, and *a_j_* and *n_j_*(**x**) are the effective radius and local number density of molecular species *j*, respectively. The summation includes DNA, ribosomes, RNAP, and cytoplasmic proteins spanning a range of molecular sizes. Source data are provided in **Table 1**. This analysis distinguishes molecular packing within the nucleoid, including DNA and other macromolecules, from that in the surrounding cytoplasm.

Surprisingly, the cytoplasm surrounding the nucleoid is substantially more crowded than the nucleoid itself at all three growth rates, with local packing fractions differing by as much as a factor of three **(SI Appendix, Fig. S4A)**. At the slowest growth rate, the nucleoid packing fraction peaks at approximately 5–8%, compared with 25% in the surrounding cytoplasm. Experiments support this finding: Woldringh et al.[108] find lower macromolecular density within the nucleoid than in the surrounding cytoplasm. This pronounced polar crowding is largely attributable to ribosome enrichment and is consistent with experimental observations of substantially slower protein diffusion near the cell poles than at mid-cell, beyond what geometric confinement alone can explain[109–112]. As overall intracellular packing increases with growth rate, this spatial asymmetry persists **(SI Appendix, Fig. S4C-E)**. Although faster-growing cells have larger volumes **(SI Appendix, Table S1)**, much of the additional intracellular space is concentrated in the cytoplasmic endcaps, which expand by as much as 33%, while the nucleoid contracts by approximately 14% **(SI Appendix, Fig. S4B)**. Thus, the increase in cell volume accompanying faster growth is distributed unevenly between the regions predominantly occupied by the transcriptional and translational machinery.

To examine the physical forces accompanying this reorganization, we calculated the osmotic pressure, П, contributed by biomolecules inside and outside the nucleoid, excluding DNA from the intranucleoid osmotic pressure calculation. The pressure difference, ΔП = П_cyt_ − П_nuc_, characterizes the osmotic imbalance acting across the nucleoid boundary, which is opposed by the chromosome’s elastic resistance to compression [113,114] (see Methods). As growth rate increases, this osmotic pressure difference increases by approximately 26%, accompanying the observed nucleoid compaction **(SI Appendix, Fig. S4B)**. Decomposition into species-specific partial pressures further reveals that larger macromolecules, particularly ribosomes and RNAP, dominate the growth-dependent increase in ΔП, despite being far less numerous than cytoplasmic proteins (**SI Appendix, Fig. S5**).

Together, these findings reveal a coupling between molecular partitioning, cytoplasmic crowding, and nucleoid compaction. As larger macromolecules become increasingly excluded from DNA-rich regions, their accumulation in the surrounding cytoplasm contributes to the osmotic pressure imbalance associated with further chromosome compression. Thus, the growth-dependent redistribution of the transcriptional and translational machinery not only accompanies chromosome compaction but also contributes to the physical forces acting on the chromosome. Yet how this increasingly compact chromosome becomes more accessible to RNAP while increasingly excluding ribosomes remains to be explained. To resolve this apparent paradox, we next characterized the pore architecture of the nucleoid.

### The bacterial chromosome’s heterogeneous pore network governs RNAP accessibility

The contrasting growth-dependent distributions of RNAP and ribosomes suggest that the overall degree of chromosome compaction is insufficient to explain its accessibility to the transcriptional and translational machinery. Here, it is important to distinguish between chromosome compaction and chromosome architecture: the extent to which the chromosome compacts versus how its internal structure is reorganized. Chromosomal DNA forms a heterogeneous polymer mesh containing interconnected pores that constrain macromolecular penetration and diffusion according to molecular size[115]. *E. coli* ’s RNAP occupies an intermediate size range, approximately half the size of ribosomes and twice that of most cytoplasmic proteins. We therefore hypothesized that growth-dependent changes in the chromosome’s pore architecture could explain the contrasting distributions of RNAP and ribosomes, while potentially influencing RNAP access to genomic promoter sites[115].

To characterize the nucleoid’s pore architecture, we performed a Voronoi analysis of the void space between DNA segments within the confined cellular geometry **(Fig. S6)**. Voronoi tessellation generates a connected network of pore pathways represented by edges between neighboring DNA regions. Each edge (*E_i_*), is assigned a characteristic pore diameter (*d_i_*), corresponding to the largest spherical particle that can be accommodated locally. Edges near the confining membrane that produced spuriously small or poorly defined voids were excluded (see *Methods*). This analysis revealed a heterogeneous pore network across all three growth conditions **(Fig. 3A–C)**.

**Figure 3:**
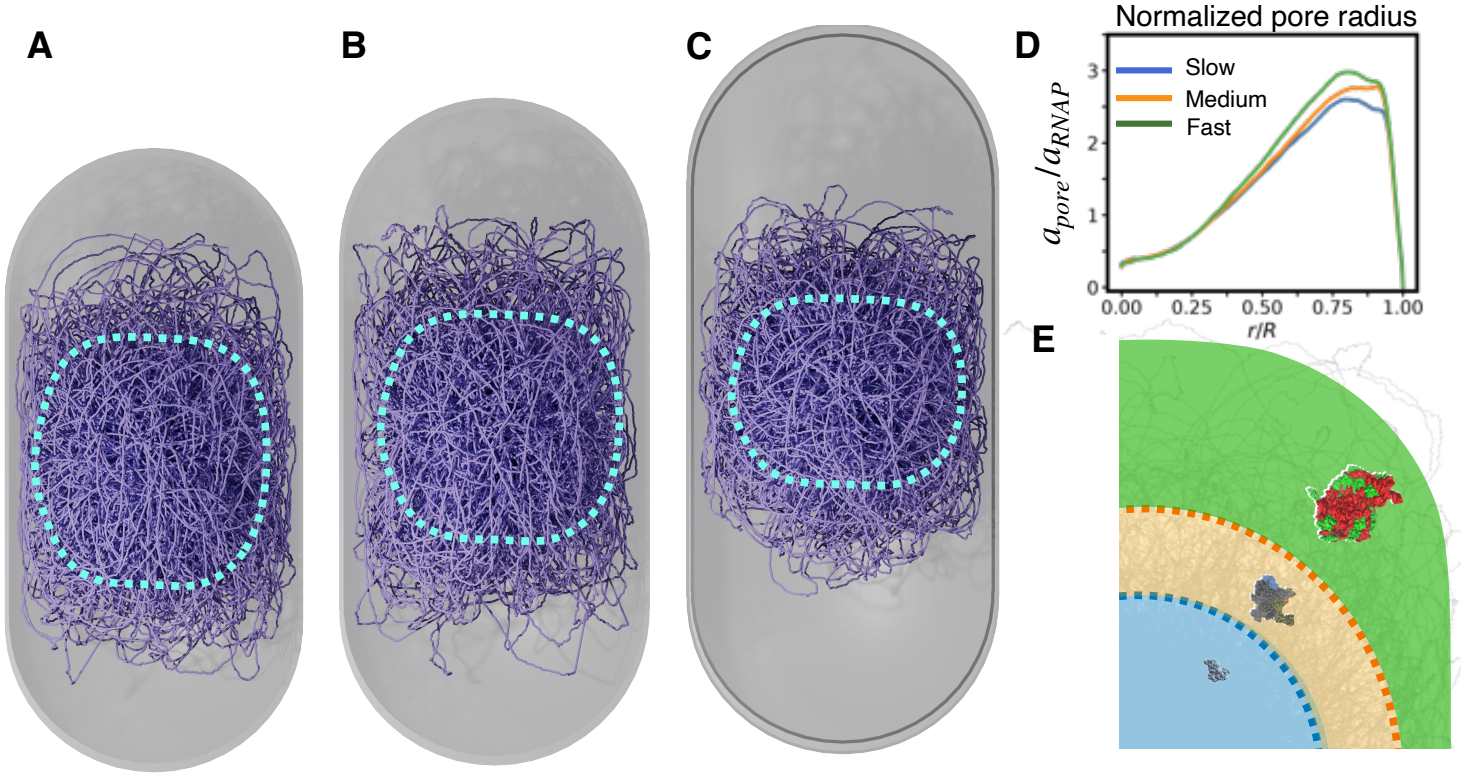
Growth-dependent chromosome remodeling produces a more compact nucleoid yet larger peripheral pores, creating a size-selective environment for macromolecular accessibility. (A–C) Representative chromosome conformations during slow, medium, and fast growth. All other macromolecules are omitted for clarity. The dotted lines delineate the 80% nucleoid region (see Methods). (D) Radial profiles of the mean pore radius normalized by the RNAP radius (*a*_pore_/*a*_RNAP_), plotted against normalized radial distance from the cell axis (*r/R*). Despite increasing chromosome compaction, peripheral pores enlarge during faster growth. (E) Size-dependent molecular accessibility within the heterogeneous nucleoid pore network: a densely packed core (blue), with mean pores smaller than RNAP; an intermediate region (orange), accommodating RNAP but largely excluding ribosomes; and an outer region (green), accommodating both. Representative small proteins, RNAPs, and ribosomes are indicated.

We quantified this heterogeneity by calculating the mean pore radius as a function of radial distance from the nucleoid center **(Fig. 3D)**. At all growth rates, pores are smallest near the center and become progressively larger toward the nucleoid periphery, consistent with the previously observed DNA density distribution **(Fig. 2D)**. Importantly, faster growth accentuates this spatial heterogeneity: pores become smaller near the nucleoid center while larger pores become more prevalent toward its periphery **(Fig. 3A–C)**. Thus, increasing chromosome compaction does not uniformly diminish pore space but instead redistributes it, producing a more tightly packed interior surrounded by a comparatively accessible periphery. It is this restructuring of chromosome architecture, rather than the extent of compaction alone, that may explain the increased penetration of RNAP during faster growth.

This restructuring is consistent with the competing physical stresses acting on the nucleoid. Cytoplasmic osmotic pressure acts inward, tending to compress the chromosome, while the elastic resistance of the DNA network and the osmotic pressure of molecules within its pores oppose compression. As cytoplasmic crowding increases during faster growth, larger macromolecules preferentially occupy accessible peripheral regions and the surrounding cytoplasm. Their redistribution contributes to the pressure imbalance that compresses the nucleoid interior, while the peripheral pore network remains comparatively open. Whether this architecture accounts for the contrasting growth-dependent distributions of RNAP and ribosomes depends on the sizes of these molecules relative to the pores.

To connect pore architecture directly to molecular accessibility, we compared the spatial distribution of pore sizes with the effective radii and observed distributions of RNAP, ribosomes, and smaller proteins.

The nucleoid contains a densely packed core with pores smaller than RNAP, surrounded by an intermediate region whose pores can accommodate RNAP but largely exclude ribosomes **(Fig. 3E)**. These intermediate pore sizes coincide with regions of pronounced RNAP enrichment, consistent with the spatial distributions observed in experiments and our simulations **(Fig. 2D)**. Thus, the chromosome’s heterogeneous pore architecture provides a size-selective physical environment that favors RNAP localization near the nucleoid periphery, even as the nucleoid becomes more compact overall.

However, this size-selective mechanism does not distinguish among genomic targets and therefore cannot by itself explain the disproportionate allocation of transcriptional resources to rrn operons. Whether this physical organization favors RNAP access to rrn operons over other genes depends on where their promoters are positioned relative to RNAP-accessible regions. We therefore next investigated how growth-dependent chromosome remodeling redistributes the seven rrn promoters within the nucleoid.

### Growth-dependent chromosome reorganization preferentially positions rrn promoters in RNAP-accessible regions

Having established that growth-dependent chromosome remodeling produces peripheral regions that preferentially accommodate RNAP, we next asked whether this spatial organization also favors RNAP access to the promoters of *rrn* operons. Although an operon can span nearly 18,000 base pairs and extend across substantial portions of the nucleoid, transcription initiates at its promoter. Thus, the spatial positioning of promoters, rather than entire operons, determines their geometric accessibility to RNAP. Importantly, the size-dependent physical interactions governing RNAP localization do not distinguish *rrn* promoters from other genomic loci. We therefore investigated two distinct questions: Does chromosome remodeling increasingly position *rrn* promoters within RNAP-accessible regions? And does this remodeling preferentially favor rrn promoters over other chromosomal promoters?

We first examined the spatial positions of the seven *rrn* promoters across the three growth conditions. Representative chromosome conformations reveal a pronounced growth-dependent redistribution **(Fig. 4A–C)**. During slow growth, only one of the seven promoters occupies an RNAP-accessible region, compared with four during fast growth. To determine whether this redistribution persists across chromosome conformations, we performed ensemble simulations and calculated the probability *P* (*N*_peri_ ≥ *N* ) of finding at least *N rrn* promoters simultaneously within RNAP-accessible regions **(Fig. 4D)**. During slow growth, the probability of finding three or more promoters in these regions is approximately 7%, increasing nearly sixfold to 41% during fast growth. Thus, growth-dependent chromosome remodeling substantially increases the likelihood that multiple *rrn* promoters simultaneously occupy regions accessible to RNAP.

**Figure 4:**
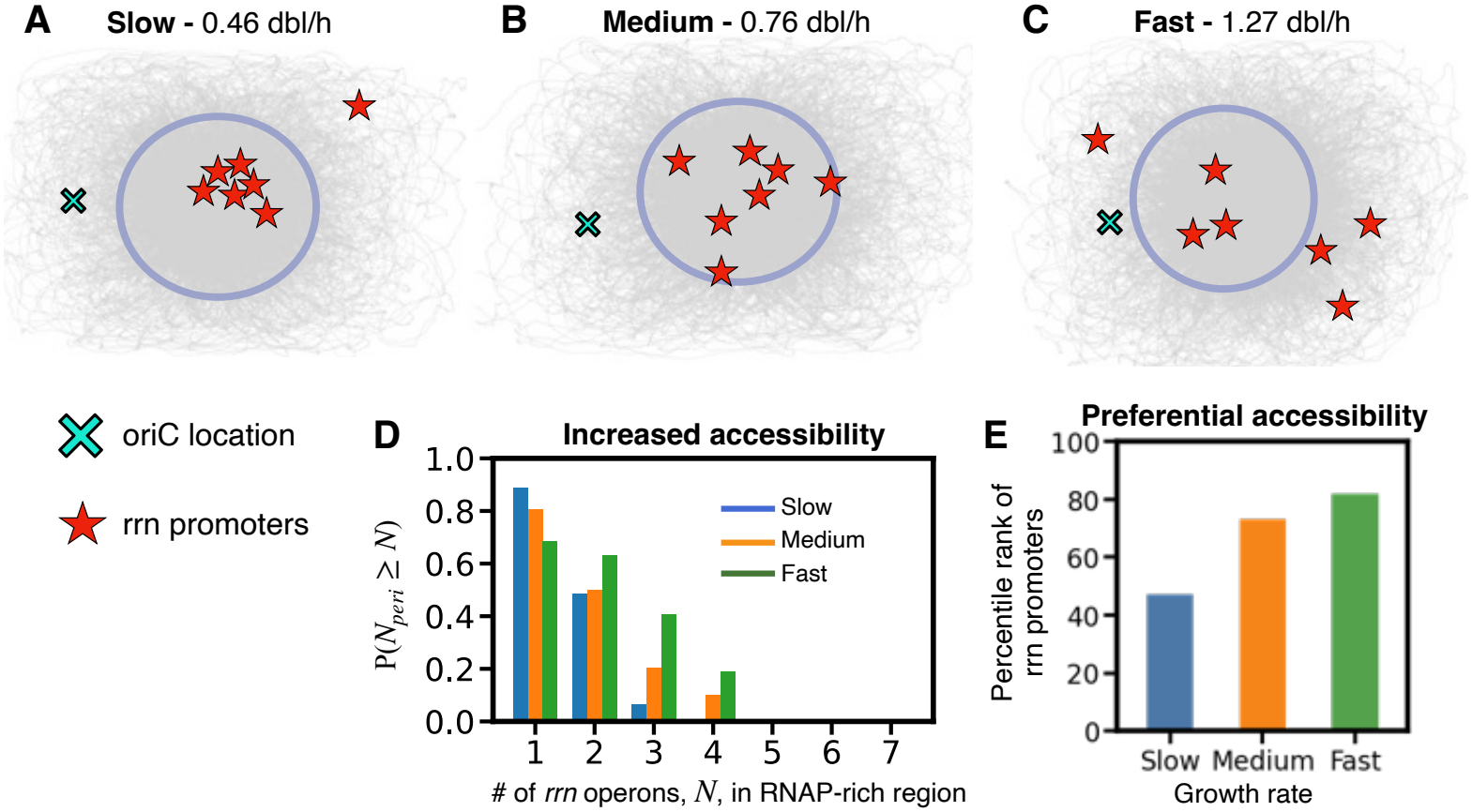
Growth-dependent chromosome remodeling preferentially brings ribosomal RNA promoters to regions where RNAP naturally accumulates. Representative chromosome conformations showing the spatial positions of the seven *rrn* promoters (red stars) at growth rates (A) 0.46 dbl/h (Slow), (B) 0.76 dbl/h (Medium), and (C) 1.27 dbl/h (Fast). The replication origin (*oriC* ) is indicated by a cyan cross. The purple circle marks the boundary beyond which the mean nucleoid pore radius exceeds the effective radius of RNAP. (D) Probability of finding at least *N rrn* promoters simultaneously within RNAP-accessible regions (*P* (*N*_peri_ ≥ *N* )). Faster growth substantially increases the likelihood that multiple *rrn* promoters simultaneously occupy these regions. (E) Percentile rank of the seven *rrn* promoters relative to 100,000 randomly sampled sets of seven other operon promoters across growth rates. The increase from the 47th to the 82nd percentile reveals that chromosome remodeling not only increases the accessibility of *rrn* promoters but preferentially positions them in RNAP-accessible regions relative to other chromosomal promoters.

However, increased accessibility alone does not establish preferential positioning. If chromosome remodeling similarly increases the accessibility of all promoters, the redistribution of *rrn* promoters would not explain why RNAP is preferentially allocated to rRNA transcription during faster growth. We therefore tested whether the growth-dependent positioning of *rrn* promoters differs from that expected for other chromosomal operons. For each growth condition, we compared the seven *rrn* promoters with 100,000 randomly sampled sets of seven other operon promoters. We identified their positions within simulated chromosome conformations and measured the occupancy of RNAP-accessible regions, defined as the number of promoters in each set located within those regions. Repeating this analysis across 5 independent simulations, we assigned each promoter set a percentile rank based on its occupancy relative to the 100,000 comparison sets **(Fig. 4E)**.

During slow growth, the *rrn* promoters rank at the 47th percentile, indicating little preferential positioning relative to other operons. During faster growth, however, their rank increases to the 82nd percentile, exceeding the occupancy of 82% of the randomly sampled promoter sets. Thus, chromosome remodeling not only increases the number of *rrn* promoters within RNAP-accessible regions but preferentially positions them there relative to other chromosomal promoters. Remarkably, the selectivity emerges from the spatial reorganization of the chromosome rather than from specific recognition of rrn promoters by RNAP.

Together, these findings reveal a physical mechanism that can facilitate the preferential allocation of RNAP to *rrn* operons during rapid growth. Growth-dependent chromosome remodeling produces two cooperating physical effects: it creates peripheral regions that increasingly accommodate RNAP and preferentially positions rrn promoters within these regions relative to other chromosomal promoters. Rather than requiring RNAP to be specifically recruited to *rrn* promoters, growth-dependent chromosome remodeling brings these promoters into regions where RNAP naturally accumulates. This spatial selectivity emerges without prescribing promoter-specific interactions or explicitly modeling transcriptional activity, demonstrating how nonspecific physical interactions can generate selective access to transcriptional machinery through chromosome organization.

## Discussion

Our findings reveal a previously unrecognized physical mechanism that may facilitate the increased rRNA transcription required for accelerated ribosome biogenesis during bacterial growth. While established biochemical mechanisms regulate RNAP availability, promoter recognition, and transcriptional activity [27,28,31,34], our results demonstrate that physical organization can independently establish spatial conditions that preferentially favor access to the genes encoding rRNA. Remarkably, although the size-dependent physical interactions governing RNAP localization do not distinguish rrn promoters from other chromosomal promoters, growth-dependent chromosome remodeling preferentially positions rrn promoters within RNAP-accessible regions. More broadly, these findings demonstrate that nonspecific physical interactions can generate selective access to transcriptional machinery through chromosome organization. Rather than viewing chromosome architecture solely as a consequence of transcriptional activity, our findings establish its potential role in shaping which genomic loci are physically accessible to transcriptional machinery.

Experimental studies have long associated nucleoid compaction, RNAP clustering, and the spatial organization of rrn operons with bacterial growth [40,41,45,47]. In particular, Jin and colleagues proposed that RNAP-rich transcriptional foci associated with actively transcribed rrn operons form near the surface of compact nucleoids[40,48,116]. These observations have raised an important question about causality: does active rRNA transcription drive RNAP clustering and chromosome reorganization, or can chromosome organization itself facilitate the spatial association of RNAP with rrn promoters? Our simulations provide evidence for the latter possibility, demonstrating that growth-dependent chromosome remodeling can establish preferential spatial accessibility of rrn promoters without explicitly modeling transcription or imposing promoter-specific interactions. This does not exclude transcription-driven reorganization. Rather, it suggests that chromosome architecture and transcriptional activity may contribute reciprocally to the spatial organization of transcriptional machinery, with physical organization facilitating RNAP access and transcription potentially reinforcing that organization. Such reciprocal coupling could contribute to the cell’s ability to sustain elevated rates of rRNA synthesis during faster growth.

Our findings also suggest that chromosome compaction and macromolecular partitioning may participate in a self-reinforcing physical process with consequences for the regulation of ribosome biogenesis and, more broadly, genome-wide gene expression. As ribosome abundance increases during faster growth, the accumulation of large macromolecules outside the nucleoid increases cytoplasmic crowding and osmotic pressure, promoting chromosome compaction and remodeling. This reorganization, in turn, alters the accessibility of the chromosome to RNAP and preferentially positions rrn promoters within RNAP-rich regions. These coupled processes raise the possibility of a physical feedback mechanism in which increased ribosome production creates intracellular conditions that further favor rRNA transcription. Such a mechanism could complement established biochemical regulation during transitions between growth states, potentially reinforcing the transcriptional response to increased growth demand. Importantly, while our simulations establish the coupling between molecular partitioning, osmotic pressure, and chromosome organization, determining whether this coupling produces feedback in gene expression, and over what timescales, remains an important open question.

An important question emerging from our findings is why growth-dependent chromosome remodeling preferentially positions rrn promoters, rather than other chromosomal promoters, within RNAP-accessible regions. Because our simulations do not prescribe promoter-specific interactions or spatial constraints, this selectivity must emerge from the physical organization of the chromosome and its interactions with the surrounding cytoplasm. The genomic positions of the seven rrn operons, their proximity to the replication origin (oriC), and the connectivity and topology of the chromosome may contribute to their preferential positioning as the nucleoid reorganizes. This raises the intriguing possibility that the genomic locations of the rrn operons may themselves contribute to the growth-dependent regulation of ribosome biogenesis. In particular, simulations that systematically relocate rrn operons along the chromosome could test whether their native genomic positions confer a physical advantage in RNAP accessibility. Complementary experiments examining the spatial positioning and transcriptional activity of relocated operons could test the biological consequences of this advantage. Incorporating additional mechanisms, including DNA supercoiling, nucleoid-associated protein-mediated bending and bridging, and explicit RNAP-promoter binding and transcription, would further help determine how this spatial selectivity influences actual transcriptional activity.

Beyond bacterial growth physiology, our findings suggest new opportunities for rational genome engineering and synthetic-cell design. Conventional approaches to controlling gene expression emphasize promoter strength, regulatory sequences, and gene dosage, but our results suggest that chromosomal position and the surrounding physical environment may provide additional design variables. In particular, selecting genomic integration sites based on their physical accessibility to transcriptional machinery under different physiological conditions could provide a physical design principle for tuning gene expression without altering regulatory sequences. Extending physically resolved whole-cell models to incorporate transcriptional dynamics could enable predictions of how genomic integration sites, chromosome architecture, and intracellular composition jointly influence gene expression. More broadly, our findings suggest that the physical organization of the chromosome is not merely a consequence of cellular activity but a potential mechanism through which nonspecific physical interactions can contribute to the selective regulation of gene expression.

## Materials and Methods

The experimental basis for constructing the physiologically specified whole-cell models is documented in the Introduction, Results, and **Table 1 and Table S1**. The SI Appendix provides detailed descriptions of the physiological parameterization and molecular representation **(Section S1)**, physical interactions and simulation methodology **(Section S2)**, and quantitative analyses of intracellular organization and genomic promoter accessibility **(Section S3)**. The principal elements of these methods are summarized below.

### Physiologically grounded whole-cell model

We constructed physically resolved whole-cell models of *Escherichia coli* at growth rates of 0.46, 0.76, and 1.27 doublings/hr using experimentally reported cellular dimensions, molecular abundances, and physicochemical properties, including growth-dependent proteome composition, nucleoid-associated protein abundances, and intracellular molecular packing **(Table 1 and Table S1)**. We represented the chromosome as a closed-loop bead–spring polymer, preserving genomic sequence order at a resolution of 10 base pairs per bead, with harmonic stretching and bending potentials governing its mechanical response. The resulting DNA persistence length of approximately 81 nm lies within the experimentally reported range **(SI Appendix, Fig. S2)**. Individual ribosomes, RNAP molecules, and cytoplasmic proteins were explicitly represented at colloidal resolution. For the explicitly resolved protein species, molecular abundances were obtained from quantitative proteomics, while effective molecular sizes and pH-dependent electrostatic charges were derived from protein structures. The remaining cytoplasmic protein mass was represented by effective neutral particles **(SI Appendix, Fig. S1)**. Intermolecular interactions account for steric exclusion and screened electrostatic forces **(SI Appendix, Section S2.1)**. All molecular constituents were confined within a spherocylindrical cellular volume with an implicit Newtonian cytosol.

### Initialization and Brownian dynamics simulations

Initial cellular configurations were generated using our previously developed swelling Monte Carlo algorithm **(SI Appendix, Fig. S3)**, adapted here to accommodate the spherocylindrical geometry of *E. coli*. Molecular constituents were initially distributed throughout the cell and progressively expanded to their physiological sizes through successive translation and swelling steps, until all constituents reached their prescribed sizes and the chromosome radius of gyration converged. The resulting configurations were subsequently evolved using Langevin dynamics, accounting for conservative intermolecular forces, viscous drag, and thermal fluctuations. Simulations were performed using LAMMPS in the freely draining approximation, with a Stokes number of 10^−4^ and a simulation timestep of 47 ps **(SI Appendix, Section S2.4)**. Intracellular spatial organization thus emerged from molecular interactions and dynamics rather than prescribed molecular distributions. The resulting spatial distributions of DNA, ribosomes, and RNAP were compared with independently measured fluorescence microscopy distributions, as described in the Results **(Fig. 2 and SI Appendix, Section S1)**.

### Intracellular organization and crowding

We calculated spatial probability distributions of macromolecules along the longitudinal cell axis, accounting for variations in sampling volume arising from cellular geometry. We quantified local molecular crowding using volumetric packing fractions evaluated on a three-dimensional spatial grid. We estimated the nucleoid dimensions from the most densely occupied spatial bins containing at least 80% of the DNA beads. Osmotic pressure contributions of macromolecules within and outside the nucleoid were calculated from the isotropic component of the per-particle stress tensor, excluding DNA contributions. The osmotic pressure difference across the nucleoid boundary was further decomposed into contributions from small and large macromolecules. Spatial distributions and physical quantities were averaged over sampled configurations and independent simulation realizations **(SI Appendix, Sections S3.1–S3.4)**.

### Nucleoid pore architecture and promoter accessibility

The heterogeneous pore structure of the chromosome was characterized through Voronoi tessellation of DNA bead positions, with each Voronoi edge assigned a characteristic pore radius based on its clearance from surrounding DNA segments. Spatial maps of the local mean pore radius were constructed in cylindrical coordinates and compared with the effective radius of RNAP to identify RNAP-accommodating regions **(SI Appendix, Section S3.5)**. Genomic promoter positions were mapped onto simulated chromosome conformations using experimentally informed positioning of the replication origin and terminus in newborn cells. Preservation of genomic sequence order and orientation allows the locations of individual promoters to be identified for each valid genomic assignment. Preferential positioning of the seven *rrn* promoters was quantified by comparing their occupancy of RNAP-accommodating regions with that of 100,000 randomly sampled sets of seven other operon promoters across independent simulation realizations **(SI Appendix, Section S3.6)**.

## Acknowledgments

This work was supported by the Alfred P. Sloan Foundation through its Matter-to-Life program (Grant No. G-2025-79212; V.S.S., G.R., R.N.Z.). The authors acknowledge computational resources provided by the University of Missouri’s Hellbender High-Performance Computing Cluster and thank the Build-A-Cell and SynCell communities for fostering scientific dialogue and the exchange of ideas. The funder had no role in study design, data collection and analysis, the decision to publish, or preparation of the manuscript.

## Author Contributions

V.S.S. and R.N.Z. conceptualized and designed the research; V.S.S., G.R., and R.N.Z. developed the methodology; V.S.S. and G.R. developed the software; V.S.S. and R.N.Z. conducted the investigation, analyzed the data, and validated the results; V.S.S. curated the data and prepared the visualizations; R.N.Z. secured funding, provided resources, and supervised and administered the project; and V.S.S. and R.N.Z. wrote the manuscript.

## Data, Materials and Software Availability

The processed Brownian dynamics simulation data supporting the findings of this study and the custom Python scripts developed for trajectory analysis and reproduction of the computational figures are publicly available at https://github.com/vishalsivasankar/ecoli-wcm. The repository contains the numerical datasets underlying the computational figures presented in the manuscript. Brownian dynamics simulations were performed using the open-source LAMMPS software package.

