## Supplemental Information for "Growth-Dependent Chromosome Remodeling Preferentially Positions Ribosomal RNA Promoters in RNAP-Accessible Regions in *Escherichia coli*"

*Correspondence: rzia@missouri.edu; vsivasankar@missouri.edu


#### S1 Physiological construction and experimental validation of the whole-cell model

The physically resolved whole-cell models developed in this study were constructed from extensive published experimental measurements of *Escherichia coli* cellular composition, molecular properties, and growth-dependent physiology, as described in the main text. Here, we provide additional details of the physical representation, simulation methodology, and analyses used to investigate the spatial organization of the chromosome and gene expression machinery.

An important distinction in our mesoscale modeling approach is between the resolution at which individual biomolecules are physically represented and the biological and physiological detail retained in the whole-cell model. Although individual macromolecules are represented at colloidal rather than atomic resolution, explicitly represented protein species retain their individual molecular identities, abundances, sizes, and electrostatic properties. The chromosome preserves genomic sequence order at a resolution of 10 base pairs, allowing the spatial positions of individual genomic loci, including transcriptional promoter sites, to be identified. Thus, molecular coarse-graining permits the physical interactions and dynamics of millions of biomolecules to be resolved simultaneously without replacing the physiological complexity of the cell with a generic representation of molecular crowding.

The experimental basis for constructing these models is documented in detail in the Introduction, Results section, and **Tables S1** and **Table 1** of the main text. These data establish the molecular composition and physical properties of *E. coli* at three growth rates, including growth-dependent changes in cellular dimensions, protein and ribosome abundances, nucleoid-associated protein composition, molecular charge distributions, and intracellular packing fraction.

Importantly, the experimentally observed intracellular distributions of DNA, ribosomes, and RNA polymerase are recovered from the physical interactions and dynamics of these molecular constituents rather than prescribed as inputs to the simulations. As demonstrated in **Figure 1** of the main text, the resulting spatial organization reproduces the principal features observed in fluorescence microscopy measurements, including nucleoid formation, ribosome exclusion from DNA-rich regions, and RNA polymerase enrichment near the nucleoid periphery.

We first describe how the experimentally characterized proteome is mapped onto its mesoscale physical representation, before presenting the interaction potentials and simulation methodology.

##### Physiologically informed colloidal representation of the proteome

The cytoplasmic protein population was constructed using the quantitative proteomics data reported by Schmidt et al.[3], who identified 2,359 proteins in Escherichia coli across 22 growth conditions. Protein abundances corresponding to the selected experimental growth conditions were used to construct the protein populations at the respective simulated growth rates. Ribosomal proteins were also excluded to avoid double counting, as these were already accounted for in the explicitly represented ribosomes and ribosomal subunits. Membrane-associated proteins, including membrane-forming proteins and transporters, as well as proteins classified as poorly

Table S1: Physiological data collection summary from *E. coli* literature.

| Parameter | Measured Quantity | # Growth Conditions | Method | Sources | Strains |
|---|---|---|---|---|---|
| **Cell size** | volume | 45 | Fluorescence microscopy | [1–5] | MG1655, BW25113 |
| | major axis | 22 | Fluorescence microscopy | [1, 4] | MG1655, BW25113 |
| | minor axis | 22 | Fluorescence microscopy | [1, 4] | MG1655, BW25113 |
| **Molecular abundance** (number of molecules) | 2,359 species of cytoplasmic proteins that have known abundances | 24 | High-resolution mass spectrometry | [3, 6] | MG1655, BW25113, NCM3722, MC4100 |
| | 2,044 species of cytoplasmic proteins that have unknown abundances | 9 | Regression fit on original data from Folin phenol calorimetric assay. The total protein mass in the cell is known; we can know the total mass of the 2,359 proteins whose abundances are known; we estimate the remaining 2,044 species radii as all being 2.7 nm and, from this, estimate their abundance. | [7] | B/r |
| | ribosomes | 9 | Regression fit on data from [7] (note (p) of Table 3) | [7] | B/r |
| | RNAP | 22 | Computed here using abundance of beta-subunit of RNA polymerase | [3] | MG1655, BW25113, NCM3722 |
| **Molecular size (radius)** | ribosome | N/A | X-ray crystallography (PDB: 4V4Q) | [8] | MRE600 |
| | RNAP | N/A | Cryo-electron microscopy (PDB: 6CA0) | [9] | – |
| | 2,359 types of cytoplasmic proteins characterized by Schmidt et al. [3] | N/A | Pipeline shown in Fig. 1; PDB via X-ray crystallography, Cryo-EM, NMR; AlphaFold2 predictions. | PDB | MG1655, BW25113 |
| | 2,044 types of cytoplasmic proteins found but not characterized by Schmidt et al. [3] | 1 | Averaging across single-cell mass spectrometry data & norm. on average protein density | [7, 10] | MG1655, BW25113 |
| **Molecular charge /electrostatic properties** | ribosome, subunits | N/A | Deduced net charge from ribosome structure | [11, 12] | – |
| | RNAP | N/A | Deduced net charge from RNAP structure | [11, 12] | – |
| | DNA | N/A | $-20e$ per 10 bp, computed here using reported linear charge density measurements | [13] | DNA oligomers |
| | Individual proteins | N/A | We used PROPKA3 [14] to estimate residue-level dissociation constant (pKa), with residues identified using structures from Protein Data Bank | PDB | MG1655, BW25113 |
| **DNA–protein binding** | Binding sites | 6 | Chip-Seq measurements | [15–19] | MG1655, BW25113; CMT940, W3110 |
| | Binding strength | N/A | Fluorescence polarization, gel-mobility shift assays | [15, 20] | MG1655 |
| | Binding structure: DNA bending angle, DNA/protein complex structure | N/A | X-ray crystallography | [15, 21–28] | MG1655, W3110, WM2724 |

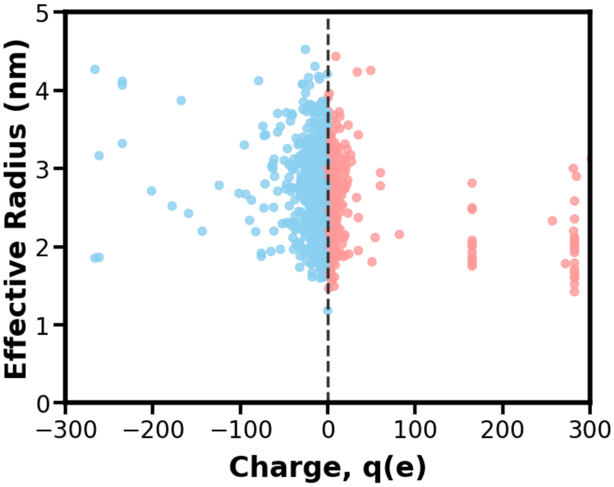


Figure S1: Distribution of effective protein radii and net electrostatic charges in *E. coli*. Effective radius and net electrostatic charge of the 1,295 explicitly represented cytoplasmic protein species obtained using the atomistic-to-colloidal mapping procedure. Each point represents a distinct protein species. Blue and red markers indicate negatively and positively charged proteins, respectively. The vertical dashed line indicates zero net charge. Protein charges were evaluated at pH $7.0$.

characterized or without functional assignments, were excluded.

To account for the remaining cytoplasmic protein mass not captured by these explicitly represented species, additional coarse-grained particles with a uniform radius of $2.7$ nm and zero net charge were introduced. Their abundance was determined such that the combined mass of the explicitly represented proteins and the additional neutral particles reproduced the measured cytoplasmic protein mass at each growth rate[7].

The size and electrostatic properties of the explicitly represented proteins were determined using the atomistic-to-colloidal mapping procedure developed previously[29]. Protein size can be estimated using empirical relationships based on molecular weight[10,30], protein density[31], or the molecular surface reconstructed from the folded protein structure. Here, we adopted the structure-based approach, using available protein structures from the Protein Data Bank (PDB) and structural predictions where necessary. For each protein, solvent-accessible residues were identified, and the molecular surface was reconstructed using the alpha-shape method based on Delaunay tessellation. The reconstructed surface was subsequently approximated by a sphere to determine the effective particle radius.

The net electrostatic charge of each protein was determined using PROPKA3[14], which predicts the $pK_a$ values of ionizable residues based on their local structural environment and solvent accessibility. These predictions were used to calculate the net charge of each protein at pH $7.0$. The resulting charge was assigned uniformly to the corresponding spherical particle, neglecting spatial variations in the surface charge distribution. The distribution of effective radii and net electrostatic charges for the 1,295 explicitly represented protein species is shown in **Figure S1**.

### S2 Physical representation and simulation methodology

#### S2.1 Intermolecular interactions

To resolve the physical interactions and dynamics of the physiologically specified molecular constituents described in Section S1, we represent individual proteins, ribosomes, RNA polymerase, and DNA segments as interacting spherical particles suspended in a Newtonian cytosol. Each particle is assigned the size and electrostatic properties of its corresponding molecular representation. This representation follows established approaches for mesoscale whole-cell simulations[29,32–34]. Intermolecular interactions account for steric exclusion and screened electrostatic forces, while the polymeric properties of the chromosome is are modeled through additional stretching and bending potentials.

Steric interactions between macromolecules are described by the hard-sphere potential

$$V_{ij}^{HS} = \begin{cases} 0, & r_{ij} > a_i + a_j, \\ \infty, & r_{ij} \leq a_i + a_j, \end{cases} \tag{1}$$

where $r_{ij} = ||\boldsymbol{r}_i - \boldsymbol{r}_j||$ denotes the center-to-center separation between particles $i$ and $j$, with positions $\boldsymbol{r}_i$ and $\boldsymbol{r}_j$ and radii $a_i$ and $a_j$, respectively. During Brownian dynamics simulations, the discontinuous hard-sphere potential is approximated by a steep, repulsive Morse potential,

$$V_{ij}^{\mathrm{morse}} = \begin{cases} 0, & r_{ij} > a_i + a_j, \\ 6kT \left[ 1 - \exp\left( -\dfrac{60(r_{ij} - a_i - a_j)}{a_{\mathrm{DNA}}} \right) \right]^2, & r_{ij} \leq a_i + a_j. \end{cases} \tag{2}$$

Here, $k$ is Boltzmann's constant, $T$ is the absolute temperature, and $a_{\mathrm{DNA}}$ is the radius of a DNA bead. This potential has previously been demonstrated to reproduce hard-sphere behavior at particle volume fractions up to $50\%$[35,36].

The atomistic-to-colloidal mapping procedure used to determine the molecular sizes and electrostatic properties of individual protein species is described in Section S1 **(Fig. S1)**.

Electrostatic interactions between coarse-grained particles are modeled using a screened Debye–Hückel potential,

$$V_{ij}^{\mathrm{elec}} = k_B T \frac{A_{ij}}{\kappa r_{ij}} \exp\left[ -\kappa (r_{ij} - a_i - a_j) \right], \tag{3}$$

where $\kappa^{-1}$ is the Debye screening length and $A_{ij}$ characterizes the electrostatic interaction strength between particles $i$ and $j$. Following[12,29,33], the interaction coefficient is determined from the effective particle charges according to

$$A_{ij} = A_i A_j, \qquad A_i = \mathrm{sign}(q_i) \sqrt{\frac{3}{4} q_{i,\mathrm{eff}}}, \tag{4}$$

with

$$q_{i,\mathrm{eff}} = 0.6 \sqrt{|q_i|} \log\left( \frac{|q_i|}{2} + 1 \right), \tag{5}$$

where $q_i$ is the nominal charge assigned to particle $i$. For proteins, this charge is obtained from the PROPKA3-based predictions[14], whereas DNA beads carry a nominal charge of $-20e$, corresponding to 10 base pairs per bead. The protein charge assignments and electrostatic interaction parameters are described in Section S1 and this subsection of the Supplementary Materials, respectively.

#### S2.2 Chromosome representation and persistence length

The bacterial chromosome is represented as a closed-loop bead-spring polymer, following established coarse-grained descriptions of DNA[37,38]. In the present model, each DNA bead represents 10 base pairs, corresponding to approximately $3.4$ nm of DNA contour length. This finer discretization provides an increased spatial resolution relative to our previous model, which employed 100 base pairs per bead. Each DNA bead carries a nominal charge of $-20e$, preserving the nominal linear charge density of the DNA backbone[13].

The mechanical response of the chromosome is governed by harmonic stretching and bending potentials,

$$V_{ij}^{s} = kT\frac{\sigma_s}{2\ell_0^2}(r_{ij} - \ell_0)^2, \tag{6}$$

$$V_{i}^{b} = kT\frac{\sigma_b}{2}(\theta_i - \theta_i^0)^2, \tag{7}$$

where $\ell_0$ is the equilibrium bond length between adjacent DNA beads, $\theta_i$ is the angle formed by three consecutive beads, and $\theta_i^0$ is the corresponding equilibrium angle. The dimensionless stretching and bending stiffness parameters, $\sigma_s$ and $\sigma_b$, were set to $32$ and $20$, respectively. The equilibrium bending angle is set to $\theta_i^0 = \pi$ throughout the chromosome.

The effective persistence length of the simulated chromosome was determined from the decay of bond-orientation correlations along the DNA contour. The bond-orientation correlation function was calculated as

$$C(j) = \langle \boldsymbol{u}(i+j) \cdot \boldsymbol{u}(i) \rangle. \tag{8}$$

where $\boldsymbol{u}_i$ is the unit vector along bond $i$, $j$ is the separation between bonds along the polymer contour, and the angular brackets denote averaging over bond pairs separated by $j$ beads.

For an unconstrained polymer, orientational correlations decay approximately exponentially with contour separation. However, confinement can introduce oscillatory behavior in the correlation function[39]. To account for this effect, the simulated correlation function was fitted using the phenomenological expression

$$C(j) = \exp\left(-\frac{j\ell_0}{\ell_p}\right)\cos\left(\frac{2\pi j\ell_0}{B}\right). \tag{9}$$

Here, $\langle \ell_0 \rangle$ is the average bond length obtained from the simulations, $\ell_p$ is the effective persistence length, and $B$ is the characteristic length scale associated with confinement-induced oscillations. Fitting this expression to the simulated bond-orientation correlations yielded a persistence length of $\ell_p = 80.58$ nm **(Fig. S2)**, within the literature-reported range of approximately $50$–$110$ nm[40,41]. The resulting fit is compared with the simulated

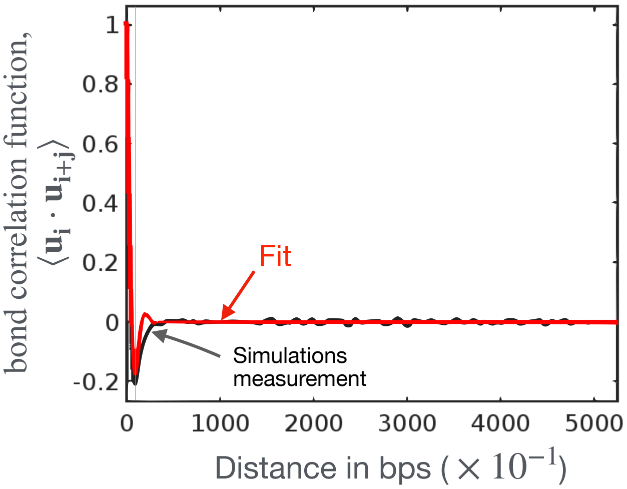


Figure S2: Estimation of the effective DNA persistence length from bond-orientation correlations. Bond-orientation correlation function calculated from the simulated chromosome (black) using eq. 8 and the corresponding fit (red) to an exponentially decaying oscillatory function (eq. 9) accounting for confinement effects. The fitted persistence length is $\ell_p = 80.58$ nm.

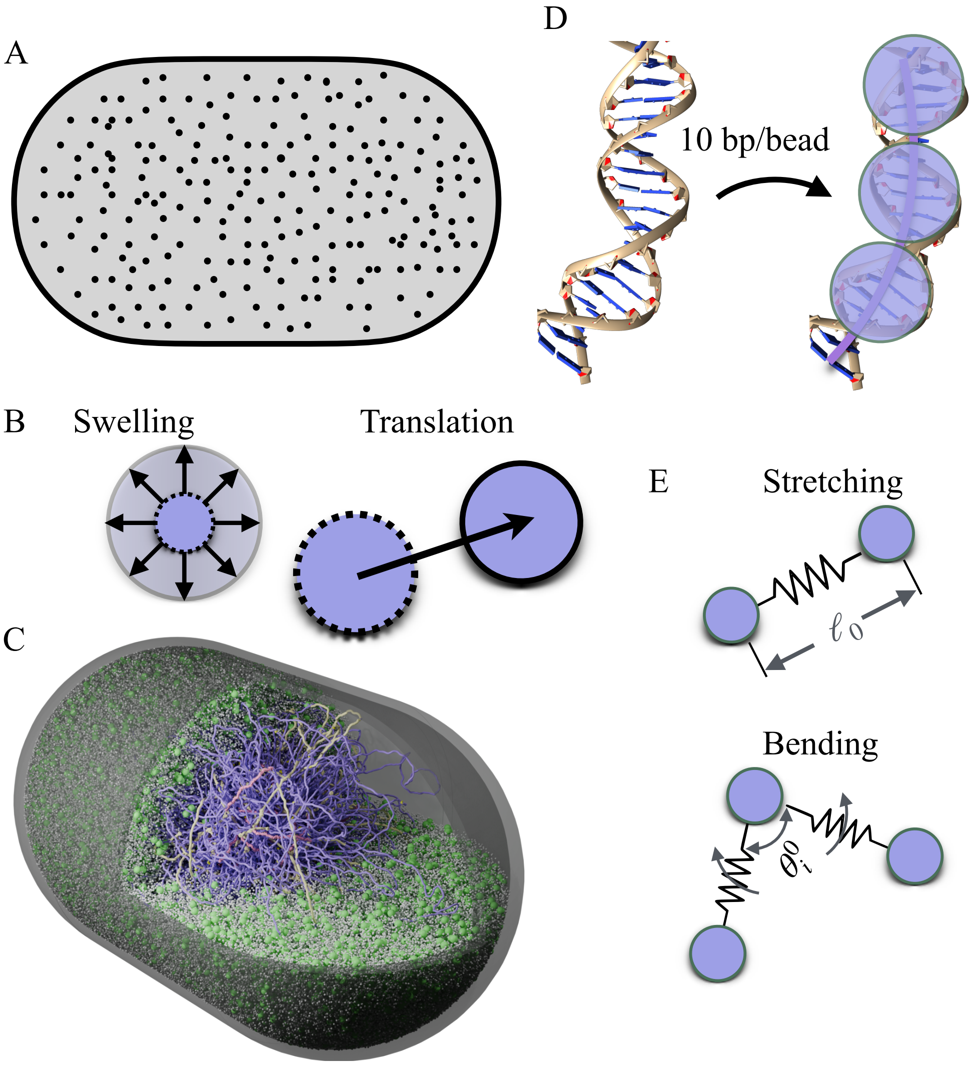


Figure S3: Schematic representation of the swelling Monte Carlo algorithm used to generate the initial cellular configuration. (A) Macromolecules are initially distributed uniformly throughout the cell as point particles, with assigned properties corresponding to their respective molecular types. (B) Monte Carlo translation and swelling steps progressively establish the spatial distribution of the macromolecules. (C) Representative equilibrated cellular configuration, showing the chromosome as a continuous polymer chain and other macromolecules as spherical colloid. (D) The chromosome is represented by interconnected DNA beads, each corresponding to 10 base pairs, (E) with harmonic stretching and bending interactions described by Eqs. (6) and (7).

bond-orientation correlation function in **Figure S2**; the agreement with the reported range[40,41] supports the choice of chromosome mechanical parameters.

#### S2.3 Swelling Monte Carlo algorithm

Initial configurations of the chromosome and cytoplasmic macromolecules are generated using the swelling Monte Carlo algorithm developed previously[29,42,43], adapted here to accommodate the spherocylindrical geometry of the *E. coli* cell. Unlike approaches that prescribe chromosome conformations or macromolecular positions based on experimentally inferred spatial arrangements, such as the Koch-curve construction employed in[34], this procedure allows the spatial organization of the cellular components to emerge from their physical interactions.

The initialization begins by placing seed points representing chromosome beads, ribosomes, RNA polymerase, and proteins at positions sampled uniformly within the cell. Each particle is assigned its molecular identity, target radius, and interaction parameters, along with the appropriate connectivity and bending interactions for chromosome beads. The system subsequently undergoes Monte Carlo translation and swelling steps, during which particles are progressively expanded toward their prescribed sizes while their positions are adjusted to accommodate steric and other intermolecular interactions. The detailed translation and swelling procedure follows the original implementation[29]. A schematic representation of the procedure is provided in **Figure S3**.

During the translation step, each particle underwent a trial displacement sampled uniformly within a cube of side length $2h$, where $h = 25$–$50$ Å, depending on the macromolecular composition. Trial displacements violating excluded-volume or confinement constraints were rejected. Otherwise, the displacement was accepted according to the Metropolis criterion,

$$P_{\mathrm{acc}} = \min\left\{1, \exp\left(-\frac{\Delta E}{k_B T}\right)\right\} \tag{10}$$

where $\Delta E$ is the change in the total system potential energy associated with the proposed displacement, $k$ is the Boltzmann constant, and $T$ is the temperature. The potential energy includes intermolecular interactions and chromosome bonding and bending potentials. A linked-cell-list algorithm was employed to accelerate the evaluation of intermolecular interactions.

Following the translation step, each particle underwent a swelling step in which its radius was progressively increased toward its prescribed target value. The updated particle radius was determined according to

$$a = \min\{a_0 + \alpha_s\, a_T, a_{cl}, a_T\},$$

where $a_0$ is the current particle radius, $\alpha_s = 0.001$ is the swelling rate, and $a_{\mathrm{cl}}$ is the maximum permissible radius that prevents particle overlap. Unlike the translation step, swelling was governed solely by geometrical constraints, without an additional Metropolis acceptance test.

In the present implementation, the confinement constraints were adapted to the spherocylindrical geometry, ensuring that particles remained within the cell boundary during translation and swelling. The procedure was continued until all particles reached their prescribed target radii $a_T$ and the chromosome radius of gyration converged. All other algorithmic parameters and convergence criteria were retained from the original implementation.

For the chromosome, bead-spring connectivity and bending interactions are incorporated to generate a continuous, closed polymer conformation. The resulting configuration provides the initial spatial distribution of the chromosome, ribosomes RNAP, and proteins for subsequent Brownian dynamics simulations.

#### S2.4 Langevin dynamics and cellular confinement

The dynamics of the coarse-grained macromolecules are simulated using a Langevin formulation that accounts for conservative intermolecular forces, viscous drag, and thermal fluctuations. The equations of motion are written as

$$\boldsymbol{m} \cdot \frac{d\boldsymbol{U}}{dt} = \boldsymbol{F}^H + \boldsymbol{F}^P + \boldsymbol{F}^B, \tag{11}$$

where $\boldsymbol{m}$ is the diagonal particle-mass matrix and $\boldsymbol{U}$ contains the particle velocities. The conservative forces $\boldsymbol{F}^P$ arise from the intermolecular interaction potentials and are calculated as

$$\boldsymbol{F}_i^P = -\nabla_{\boldsymbol{r}_i} V, \tag{12}$$

where the total potential energy is

$$V = \sum_{i,j} \left( V_{ij}^{\mathrm{morse}} + V_{ij}^{s} + V_{ij}^{\mathrm{elec}} \right) + \sum_{i} V_i^b. \tag{13}$$

The hydrodynamic contribution is evaluated in the freely draining approximation, neglecting hydrodynamic interactions between particles. In the absence of externally imposed flow, the viscous drag on each spherical particle follows Stokes' law,

$$\boldsymbol{F}^H = -6\pi\mu \boldsymbol{a} \cdot \boldsymbol{U}, \tag{14}$$

where $\mu$ is the cytosolic viscosity and $\boldsymbol{a}$ is the diagonal matrix of particle radii.

Thermal fluctuations are represented by stochastic forces,

$$\boldsymbol{F}^B = \boldsymbol{A} \cdot \boldsymbol{\Psi}, \tag{15}$$

where $\boldsymbol{\Psi}(t)$ is a Gaussian white-noise process satisfying

$$\langle \boldsymbol{\Psi}(t) \rangle = 0, \tag{16}$$

$$\langle \boldsymbol{\Psi}(t_0) \boldsymbol{\Psi}(t_0 + t) \rangle = \delta(t) \boldsymbol{I}, \tag{17}$$

and the fluctuation–dissipation theorem requires

$$\boldsymbol{A}^2 = 2kT(6\pi\mu \boldsymbol{a}). \tag{18}$$

Here, $\boldsymbol{I}$ is the identity matrix and $\delta(t)$ is the Dirac delta distribution.

The Langevin equations are integrated using the `langevin` integrator implemented in LAMMPS. A Stokes number of $St = 10^{-4}$ is employed to approximate overdamped Brownian dynamics, with a simulation timestep of $47$ ps, consistent with our previous implementation[33].

Confinement of macromolecules within the spherocylindrical cell is imposed through a repulsive wall force, extending the spherical confinement formulation of our previous works[29,33]. The cell comprises a cylinder of length $L$ and radius $R$, with hemispherical endcaps centered at $x = \pm L/2$. The radial vector of particle $i$, measured from the cylinder axis or the center of the corresponding hemisphere, is given by

$$\boldsymbol{r}_i^W = \begin{cases} (x_i + L/2, y_i, z_i), & x_i < -L/2, \\ (0, y_i, z_i), & |x_i| \leq L/2, \\ (x_i - L/2, y_i, z_i), & x_i > L/2. \end{cases} \tag{19}$$

The repulsive wall force acting on particle $i$ is then given by

$$\boldsymbol{F}_i^W = \begin{cases} -K(\|\boldsymbol{r}_i^W\| - R + a_i)^2 \hat{\boldsymbol{e}}_r, & \|\boldsymbol{r}_i^W\| \geq R - a_i, \\ 0, & \|\boldsymbol{r}_i^W\| < R - a_i. \end{cases} \tag{20}$$

where $\hat{\boldsymbol{e}}_r = \boldsymbol{r}_i^W / \|\boldsymbol{r}_i^W\|$ is the outward radial unit vector, $a_i$ is the particle radius, and $K$ controls the strength of the confining force.

### S3 Characterization of intracellular organization

#### S3.1 Spatial probability distributions

To characterize the spatial organization of macromolecules within the cell, we calculate the probability density distributions of different molecular species along the longitudinal axis of the cell. For a given configuration, the microscopic probability density of a molecular species $\alpha$ containing $N_\alpha$ particles is defined as

$$P(\boldsymbol{r}) = \frac{1}{N_\alpha} \sum_{k=1}^{N_\alpha} \delta(\boldsymbol{r} - \boldsymbol{r}_k), \tag{21}$$

where $\boldsymbol{r}_k$ denotes the position of particle $k$ and $\delta$ is the three-dimensional Dirac delta distribution.

Unlike the spherical geometry considered in our previous work[29], the present model employs a spherocylindrical cell geometry. Consequently, the spatial distributions are characterized along the longitudinal coordinate $x$, rather than the radial distance from the cell center. The cell is partitioned into axial bins perpendicular to its longitudinal axis, and particle positions are accumulated over sampled simulation configurations to construct spatial histograms.

For each molecular species or group $\alpha$, the volume-normalized probability density in bin $i$ is calculated as

$$P_\alpha(x_i) = \frac{N_{\alpha,i}}{N_\alpha^{\mathrm{tot}} \Delta V_i}, \tag{22}$$

where $N_{\alpha,i}$ is the number of particle observations in bin $i$ accumulated over the sampled configurations, $N_\alpha^{\mathrm{tot}}$ is the total number of observations across all bins, and $\Delta V_i$ is the volume of the corresponding spatial bin.

The bin volumes are determined analytically from the spherocylindrical cell geometry. For bins within the cylindrical portion of the cell, the volume is

$$\Delta V_i = \pi R^2 \Delta x_i, \tag{23}$$

where $R$ is the cell radius and $\Delta x_i$ is the axial bin width. For bins intersecting the hemispherical end caps, the volumes are calculated from the corresponding spherical segments. This geometric correction accounts for variations in the available volume along the cell axis, ensuring that the probability density satisfies

$$\sum_i P_\alpha(x_i) \Delta V_i = 1. \tag{24}$$

The probability distributions are calculated independently for each simulation run. For $M$ independent realizations, the ensemble-averaged probability density is obtained as

$$\overline{P}_\alpha(x_i) = \frac{1}{M} \sum_{m=1}^{M} P_\alpha^{(m)}(x_i), \tag{25}$$

where $P_\alpha^{(m)}(x_i)$ is the probability density calculated from realization $m$. The ensemble-averaged spatial probability distributions are presented in **Figure 2D** in dimensionless form as $\overline{P}_\alpha(x)R^3$, where $R$ is the cell radius. This normalization removes the volumetric dimensions of the probability density and facilitates comparison of the spatial distributions across different molecular species and growth conditions.

#### S3.2 Spatial volume fraction distributions

To characterize the spatial organization and local crowding of macromolecules within the cell, we calculate their volume fraction distributions using a three-dimensional Cartesian grid. The cellular domain is discretized into voxels of dimensions $\Delta x$, $\Delta y$, and $\Delta z$, each having a volume $\Delta V = \Delta x \Delta y \Delta z$. For each molecular species $\alpha$,

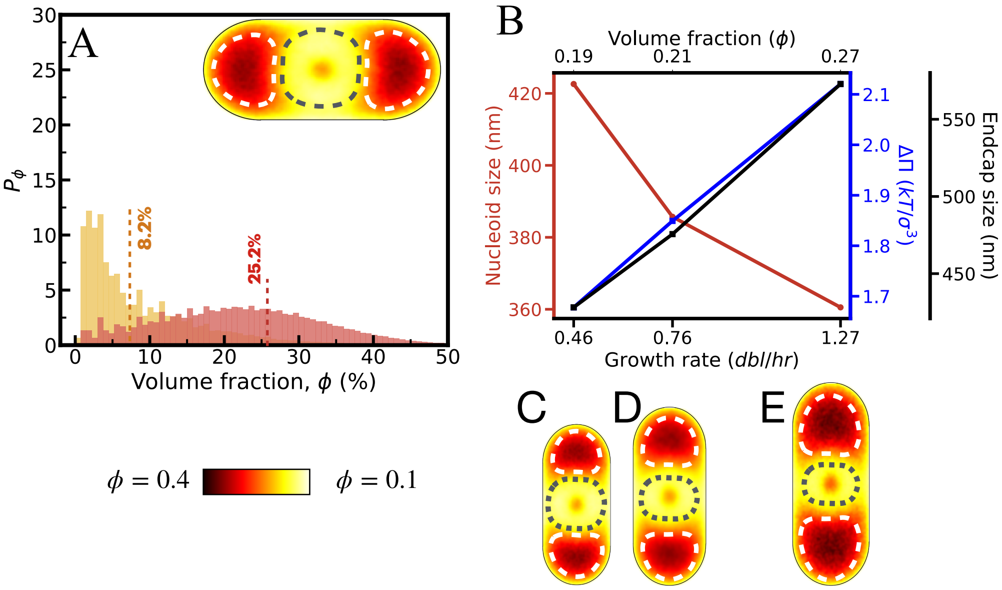


Figure S4: **Intracellular packing, nucleoid size, and osmotic pressure.** (A) Probability density distributions, $P_\phi$, of local biomolecular packing fraction, $\phi$, inside (yellow) and outside (red) the nucleoid under slow-growth conditions. Dashed lines indicate the mean packing fraction in each region. **Inset**: Spatial map of $\phi$. (B) Growth-dependent variation in nucleoid size (red), cytoplasmic endcap size (black), and osmotic pressure difference between the cytoplasm and nucleoid, $\Delta\Pi = \Pi_{\mathrm{cyt}} - \Pi_{\mathrm{nuc}}$ (blue). The upper horizontal axis indicates the corresponding total cellular packing fraction. (C–E) Spatial maps of $\phi$ at 0.46, 0.76, and 1.27 dbl/h, respectively, with relative cell dimensions drawn to scale. Dashed black lines delineate the nucleoid envelope, defined as the region enclosing the densest 80% of chromosomal DNA (see S3.3).

particles are assigned to voxels according to the positions of their centers. The volume of each coarse-grained particle is calculated from its spherical representation as $v_\alpha = 4\pi a_\alpha^3/3$, where $a_\alpha$ is the corresponding particle radius.

The local volume fraction in voxel $(i, j, k)$ is calculated by summing the volumes of all particles whose centers lie within that voxel, normalized by the voxel volume,

$$\phi_{ijk} = \frac{1}{\Delta V} \sum_{\alpha} n_{\alpha,ijk} v_\alpha, \tag{26}$$

where $n_{\alpha,ijk}$ is the number of particles of species $\alpha$ assigned to voxel $(i, j, k)$. This procedure yields a three-dimensional representation of the local macromolecular volume fraction.

To visualize the spatial distribution of macromolecular crowding, the three-dimensional volume fraction field is projected onto the $xy$-plane by averaging along the $z$-direction,

$$\phi_{ij}^{(m)} = \frac{1}{N_z} \sum_{k=1}^{N_z} \phi_{ijk}^{(m)}, \tag{27}$$

where $N_z$ is the number of voxels along the $z$-direction and $m$ denotes an independent simulation realization.

The projected volume fraction fields are subsequently averaged over $M$ independent simulation realizations to obtain the ensemble-averaged spatial distribution,

$$\overline{\phi}_{ij} = \frac{1}{M} \sum_{m=1}^{M} \phi_{ij}^{(m)}. \tag{28}$$

The resulting two-dimensional field characterizes the average spatial distribution of macromolecular volume fraction within the cell.

To characterize the spatial extent of the dense cytoplasmic regions near the cell poles, we identify contours from the smoothed, ensemble-averaged cytoplasmic volume fraction distribution. The contour threshold is defined as the 70th percentile of the nonzero volume fraction values, thereby identifying regions of relatively high macromolecular occupancy. The axial extent of each identified contour is calculated as

$$L_{\mathrm{cap}} = x_{\mathrm{max}}^{\mathrm{contour}} - x_{\mathrm{min}}^{\mathrm{contour}}, \tag{29}$$

where $x_{\mathrm{max}}^{\mathrm{contour}}$ and $x_{\mathrm{min}}^{\mathrm{contour}}$ are the maximum and minimum longitudinal coordinates of the corresponding contour. The resulting axial extent, $L_{\mathrm{cap}}$, is reported as the end-cap size in **Fig. S4**.

#### S3.3 Nucleoid size characterization

The spatial extent of the nucleoid is characterized using a cumulative probability-based approach applied to the distribution of DNA beads. For each sampled configuration, a two-dimensional histogram of DNA bead positions is constructed along the longitudinal coordinate $x$ and radial coordinate $r = \sqrt{y^2 + z^2}$. The histogram bins are ranked in descending order of occupancy, and the most populated bins are progressively selected until their cumulative occupancy accounts for at least $80\%$ of the DNA beads. This procedure identifies the densely populated region of the chromosome while excluding sparsely occupied regions from the nucleoid size estimation.

The DNA beads belonging to the selected bins are subsequently used to determine the dimensions of an effective spherocylindrical nucleoid. The cylindrical length, $L_{\mathrm{nuc}} = x_{\mathrm{max}} - x_{\mathrm{min}}$, is determined from the minimum and maximum longitudinal coordinates of the selected beads, while the nucleoid radius, $R_{\mathrm{nuc}}$, is defined as the maximum radial distance among these beads. Both dimensions are evaluated independently for each sampled configuration.

For each independent simulation realization, the nucleoid dimensions are averaged over the sampled configurations to obtain their time-averaged values. These quantities are subsequently averaged across independent realizations, with the variability between realizations quantified using the sample standard deviation. The ensemble-averaged cylindrical half-length, $\overline{L}_{\mathrm{nuc}}/2$, is reported as the characteristic nucleoid size in **Fig. S4**. The instantaneous nucleoid dimensions are also used to define the nucleoid and surrounding cytoplasmic regions for the osmotic pressure analysis.

#### S3.4 Osmotic pressure

To characterize the mechanical environment associated with macromolecular organization, we calculate the osmotic pressure contributions of different molecular species within the nucleoid and surrounding cytoplasm. The pressure is evaluated from the isotropic component of the per-particle stress tensor,

$$\Pi_{\alpha}^{\Omega}(t) = -\frac{1}{3V_{\Omega}(t)} \sum_{i \in \alpha, \Omega} \left[ S_{i,xx}(t) + S_{i,yy}(t) + S_{i,zz}(t) \right], \tag{30}$$

where $\Pi_{\alpha}^{\Omega}$ is the pressure contribution of molecular species $\alpha$ within region $\Omega$, $V_{\Omega}$ is the corresponding region volume, and $S_{i,xx}$, $S_{i,yy}$, and $S_{i,zz}$ are the diagonal components of the per-particle stress tensor. The summation includes particles whose centers lie within the specified region, with DNA contributions excluded from the reported osmotic pressure.

The nucleoid is approximated as a spherocylindrical region whose dimensions evolve with the simulated chromosome configuration. At each sampled time, the nucleoid geometry is characterized by its cylindrical length $L_{\mathrm{nuc}}(t)$ and radius $R_{\mathrm{nuc}}(t)$. The nucleoid and cell volumes are determined by discretizing the simulation domain into a three-dimensional Cartesian grid and identifying voxels whose centers lie within the corresponding spherocylindrical boundaries. The cytoplasmic volume is calculated as $V_{\mathrm{cyt}}(t) = V_{\mathrm{cell}} - V_{\mathrm{nuc}}(t)$. Macromolecules are assigned to the nucleoid or cytoplasmic region based on their center positions relative to the instantaneous nucleoid boundary.

The total osmotic pressure within each region is obtained by summing the contributions from all non-DNA macromolecular species. The resulting osmotic pressure difference between the nucleoid and surrounding cytoplasm is defined as

$$\Delta\Pi(t) = \Pi^{\mathrm{cyt}}(t) - \Pi^{\mathrm{nuc}}(t). \tag{31}$$

For each independent simulation realization, the osmotic pressure difference is averaged over the sampled configurations, and the resulting time-averaged values are subsequently averaged across independent realizations. The ensemble-averaged total osmotic pressure difference, $\overline{\Delta\Pi}$, presented in **Fig. S4**, is calculated as

$$\overline{\Delta\Pi} = \frac{1}{M} \sum_{m=1}^{M} \langle \Delta\Pi \rangle_m , \tag{32}$$

where $M$ is the number of independent realizations and $\langle \cdot \rangle_m$ denotes the temporal average within realization $m$. The variability between independent realizations is quantified using the sample standard deviation.

To investigate the relative contributions of different macromolecular populations to the osmotic pressure difference, we further decompose $\Delta\Pi$ according to particle size. Macromolecules are classified into small ($a < 5$ nm) and large ($a \geq 5$ nm) macromolecules based on their effective spherical radii. The total osmotic pressure difference is expressed as $\Delta\Pi = \Delta\Pi_{\mathrm{small}} + \Delta\Pi_{\mathrm{large}}$, where each contribution is calculated from the difference between the corresponding cytoplasmic and nucleoid pressures. These contributions are time-averaged within each realization and subsequently ensemble-averaged following the procedure described above.

Smaller macromolecules, consisting predominantly of cytoplasmic proteins, contribute the majority of the total osmotic pressure difference, with their contribution remaining nearly constant across growth rates **(Fig. S5)**. In contrast, the contribution from larger macromolecules, primarily ribosomes and RNAP, increases substantially with growth rate, from approximately $0.06$ to $0.22$ $k_BT/a^3$. Thus, although smaller cytoplasmic proteins dominate the absolute osmotic pressure difference, its growth-dependent increase is driven predominantly by larger macromolecules.

#### S3.5 Voronoi analysis of nucleoid pore structure

The porous microstructure of the nucleoid is characterized using a Voronoi-based analysis following the approach of[29,44], with modifications to account for confinement by the cell membrane. Voronoi tessellation of the DNA bead positions generates a network of interconnected pathways through the DNA-excluded void space. Each pore is represented by a Voronoi edge $E_i$, which serves as the centerline of an effective cylindrical passage with radius $a_i^{\mathrm{pore}}$. This radius corresponds to the maximum size of a spherical particle that can pass through the corresponding pore without overlapping the surrounding DNA beads. Voronoi edges near the confining membrane that produce spurious pore-size estimates are excluded from the analysis **(Fig. S6)**. The radial variation in pore size is characterized by calculating the mean pore radius as a function of radial distance from the cell axis, as presented in **Figure 3**.

To quantify the spatial variation in pore sizes along both the axial and radial directions, the pore radii $a_i^{\mathrm{pore}}$ are binned in cylindrical coordinates $(x, r)$, where $x$ is the longitudinal coordinate and $r = \sqrt{y^2 + z^2}$ is the radial distance from the cell axis. The local mean pore radius is obtained by averaging the pore radii assigned to each spatial bin.

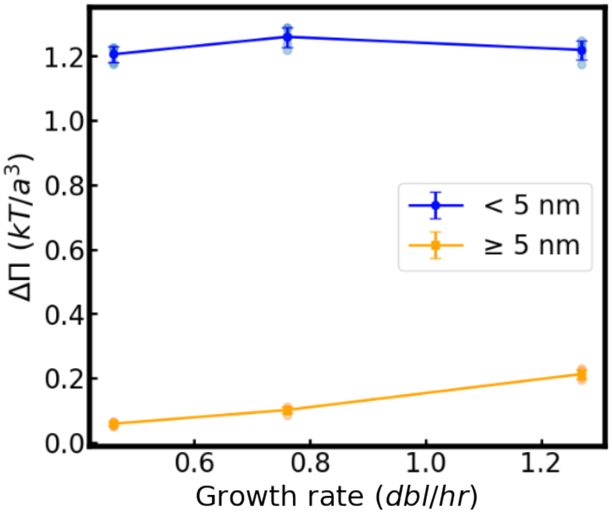


Figure S5: **Size-dependent contributions to the osmotic pressure difference across the nucleoid boundary.** Contributions from small ($a < 5$ nm, blue) and large ($a \geq 5$ nm, orange) macromolecules as a function of growth rate. The smaller population consists predominantly of cytoplasmic proteins, whereas the larger population comprises primarily ribosomes and RNAP. Symbols represent ensemble-averaged values, with error bars indicating the standard deviation across independent simulation realizations.

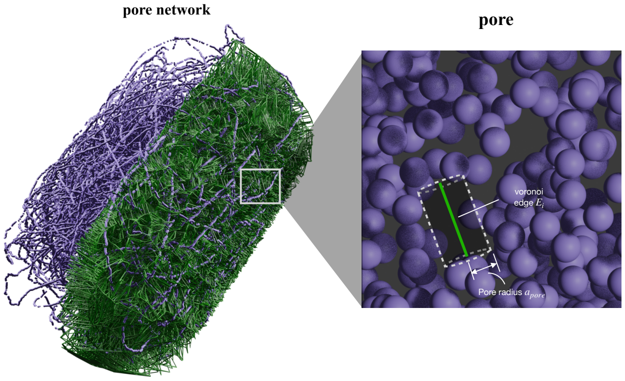


Figure S6: Schematic of the Voronoi-based pore-network, illustrating the definition of pore radius and the Voronoi edges used to characterize the nucleoid mesh.

#### S3.6 Genomic promoter positioning and preferential accessibility

We assign genomic coordinates based on the experimentally observed organization of newborn *E. coli* cells, in which *oriC* and the terminus (*ter*) occupy opposite peripheral regions of the nucleoid[45]. Accordingly, we select genomic assignments in which *oriC* and *ter* lie near the longitudinal nucleoid axis and are axially separated by at least 90% of the maximum admissible separation. Because our coarse-grained chromosome preserves genomic sequence order and orientation, each candidate *oriC* assignment uniquely determines the positions of all other genomic loci, including the seven *rrn* promoters and other annotated chromosomal promoters.

The two-dimensional pore-radius maps were then used to classify promoter positions according to whether the mean pore radius was greater or smaller than the effective RNAP radius. Assuming rotational symmetry about the longitudinal cell axis, the contour at which these radii are equal defines a boundary separating RNAP-accommodating and RNAP-restrictive regions. For each chromosome configuration and valid genomic assignment, we determined the number of *rrn* promoters occupying RNAP-accommodating regions and calculated the probability $P(N_{\text{acc}} \geq N)$ of finding at least $N$ such promoters simultaneously in these regions **(Figure 4D)**. To assess whether this positioning was preferential to *rrn* promoters, we compared their occupancy against 100,000 randomly sampled sets of seven other annotated chromosomal promoters **(Figure 4E)**, preserving their genomic coordinates in the coarse-grained chromosome representation.

[33] D. Valverde-Mendez, A. M. Sunol, B. P. Bratton, M. Delarue, J. L. Hofmann, J. P. Sheehan, Z. Gitai, L. J. Holt, J. W. Shaevitz, and R. N. Zia, “Macromolecular interactions and geometrical confinement determine

the 3d diffusion of ribosome-sized particles in live escherichia coli cells,” *Proceedings of the National Academy of Sciences*, vol. 122, no. 4, p. e2406340121, 2025.

[34] B. R. Gilbert, Z. R. Thornburg, T. A. Brier, J. A. Stevens, F. Grünewald, J. E. Stone, S. J. Marrink, and Z. Luthey-Schulten, “Dynamics of chromosome organization in a minimal bacterial cell,” *Frontiers in Cell and Developmental Biology*, vol. 11, p. 1214962, 2023.

[35] J. G. Wang, U. Dhumal, M. E. Zakhari, and R. N. Zia, “The elusive fluid-and-crystal coexistence state in simulations of monodisperse, hard-sphere colloids,” *AIChE Journal*, vol. 72, no. 6, p. e70275, 2026.

[36] R. N. Zia, B. J. Landrum, and W. B. Russel, “A micro-mechanical study of coarsening and rheology of colloidal gels: Cage building, cage hopping, and smoluchowski’s ratchet,” *Journal of Rheology*, vol. 58, no. 5, pp. 1121–1157, 2014.

[37] A. Vologodskii, *Biophysics of DNA*. Cambridge University Press, 2015.

[43] G. Roure, *Microhydrodynamics of droplets and particles: applications in microfluidics and agglomeration*. PhD thesis, University of Colorado at Boulder, 2023.

[44] B. K. Ryu and R. N. Zia, “Size-selective characterization of porous media via tortuous network analysis,” *Journal of Rheology*, vol. 66, no. 1, pp. 219–233, 2022.

[45] H. Niki and S. Hiraga, “Polar localization of the replication origin and terminus in escherichia coli nucleoids during chromosome partitioning,” *Genes & development*, vol. 12, no. 7, pp. 1036–1045, 1998.
